# Active transport of RecA filaments enables genome-wide homology search

**DOI:** 10.64898/2026.12.03.771082

**Authors:** Ankit Gupta, Inchara S. Adhikashreni, Alexander Schleiffer, Anjana Badrinarayanan, Anton Goloborodko

## Abstract

Homology-directed repair requires broken DNA to locate its intact copy. This homology search is performed by RecA/Rad51 nucleoprotein filaments, but how filaments find their targets within a massive and crowded genome remains unknown. In *Caulobacter crescentus*, RecA filaments repeatedly traverse the cell, and this movement requires the SMC-family ATPase RecN. Guided by experimental observations, we propose that filament-bound RecN molecules act as motors, pushing against chromosomal DNA to propel the filament through the nucleoid. Our model explains how filaments can be moved by a few RecN complexes and reproduces the search times and the conformation of filament-adjacent DNA segments. The same mechanism accounts for cell-spanning filaments in *E. coli* and works in spherical cells. We propose active filament transport as a conserved solution to bacterial homology search.

## Introduction

Homology-directed repair (HDR) restores genetic information lost at DNA double-strand breaks by copying it from an intact homologous template. The key step of this process is homology search, which relocates breaks to their corresponding sequences elsewhere in the genome (*1*, *2*). The search is driven by nucleoprotein filaments that form at breaks through single-strand DNA resection and coating by RecA in bacteria or Rad51 in eukaryotes. How these filaments efficiently navigate massive, crowded genomes to find a single target sequence remains a central puzzle in recombination biology.

In classical models of DNA target search, macromolecules combine one-dimensional sliding along the contour (*2–4*), three-dimensional diffusion (*5*), and intersegmental transfer between spatially proximal DNA segments (*6*). Filament extension may further accelerate this local search by interrogating multiple DNA segments in parallel (*2*, *4*, *7–9*). At cellular scales, DNA diffusion and damage-induced locus mobility are thought to bring distant genomic regions into contact with the filament (*10–12*). In *E. coli*, stiff, cell-spanning RecA filaments (*13*, *14*) have been proposed to accelerate search via reduced dimensionality, i.e. by reducing the distance between the homologous target and the filament to the narrow radial width of the cell (*13*).

Active, energy-consuming mechanisms have also been proposed to accelerate homology search at cellular scales in eukaryotes. In budding yeast, dynamic cycles of Rad51 filament extension, shrinkage, and reorientation are thought to expand the nuclear volume sampled by the break (*15*), whereas in mammalian cells, the Structural Maintenance of Chromosomes (SMC) complex cohesin has been proposed to scan chromatin past the RAD51-coated break via loop extrusion (*16*, *17*). Whether bacterial homology search can be explained by passive filament geometry alone, or also requires active mechanisms to explore the nucleoid, remains unresolved.

Our previous work identified pronounced large-scale dynamics of RecA filaments during homology search in *Caulobacter crescentus*. Following a double-strand break, RecA filaments repeatedly translocated across the cell, and these movements were required for efficient homology search (*18*) (Fig. 1A). Filament translocation depended on RecN, a conserved ATPase belonging to the SMC-family of proteins (Fig. 1B). RecN has long been implicated in double-strand break repair (*19–23*), yet it remains unclear what molecular function it performs during homologous recombination, how it contributes to large-scale RecA filament translocation, and how such movement enables efficient genome-wide search.

**Figure 1:**
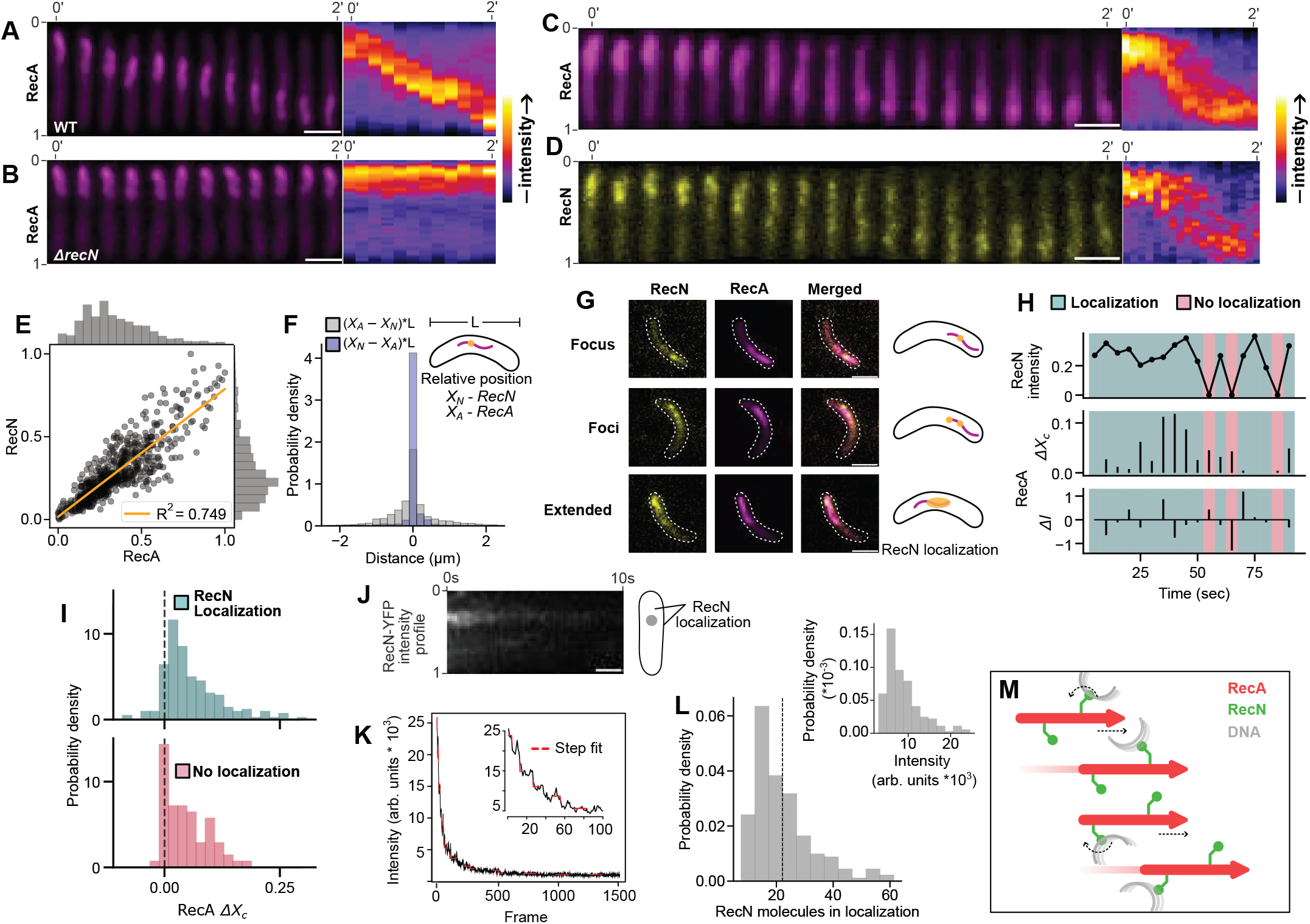
RecN dynamically associates with translocating RecA filament. **A**) Representative montage and kymograph of RecA-YFP position normalized to cell length in wild type (WT) cells (Imaging interval-10 seconds, scale bar-2 µm). **B)** Representative montage and kymograph of RecA-YFP position normalized to cell length in cells lacking recN (*ΔrecN*). (Imaging interval-10 seconds, scale bar-2 µm). **C)** Representative montage and kymograph of RecA-mCherry position normalized to cell length. (Imaging interval – 5 seconds, scale bar-2µm). **D)** Representative montage and kymograph of RecN-YFP position normalized to cell length in the same cell as (C). **E)** Correlation plot of normalized intensities of RecA (X-axis) and RecN (Y-axis) accompanied with corresponding frequency distributions for representative cell shown in (C, D). **F)** Probability density of inter-localization distance of RecN with RecA (purple) (n = 561 datapoints pooled from three independent repeats) and RecA with RecN (grey) (n = 1114 datapoints pooled from three independent repeats). **G)** Representative cells showing different types of RecN localization (yellow)-focus (top), foci (centre) and extended (bottom) with a RecA filament (magenta). (scale bar – 2 µm). Schematics representing each type of localization associated with a RecA filament are shown on the right. **H)** (top) Representative burst plot showing RecN intensities normalized to total cell intensity in the presence (teal) and absence (pink) of RecN localization tracked over a single traversal. (centre) Representative burst plot of centroid steps (Δxc) of RecA filament corresponding to presence (teal) and absence (pink) of RecN localization in the traversal. (bottom) Representative burst plot of change in RecA filament length corresponding to presence of RecN localization in the traversal. **I)** Probability density of centroid steps (Δxc) of RecA filament when RecN is present (blue) or absent (pink) at tn (n = at least 100 data points pooled from four independent repeats). **J)** Kymograph of RecN-YFP position normalized to cell length tracked till bleaching. (right) Schematic to show RecN localization from where intensity is quantified. **K)** Photobleaching trace of RecN-YFP localization in the cell imaged without delay. (inset) Zoomed in view of intensity bleaching trace over first 100 frames. Black line indicates photobleaching trace and red dotted line indicates step fit to photobleaching trace. **L)** Probability density of RecN intensity (inset) and number of molecules in the localization (n = 187 datapoints pooled from three independent repeats). Black dotted line indicates the mean of distribution. **M)** Illustration of the proposed mechanism of RecA filament motion driven by DNA-dependent, RecA-associated RecN.

Here, we show that RecN dynamically associates with RecA filaments and that its ATPase activity drives their long-range translocation. Combining quantitative imaging with coarse-grained polymer modelling, we propose a mechanism in which filament-associated RecN acts as a DNA motor, engaging surrounding chromosomal DNA to generate forces that propel the searching filament through the nucleoid. The model accounts for the observed filament dynamics and reveals how the physical properties of RecA and chromosomal DNA determine robust homology search. Extending this model across bacterial species and cell geometries suggests that active repositioning of the homology-searching filament can reconcile distinct modes of bacterial homology search. Together, our results identify active transport of the homology-recognition filament as a broadly conserved strategy for genome-wide homology search.

## Results

### RecN dynamically associates with RecA filaments and drives their translocation

To investigate the basis for RecN’s role in RecA filament movement, we performed dual-color imaging of RecA and RecN upon DSB induction (Fig. 1C–D). Endogenously expressed RecN carrying a C-terminal YFP fusion supported wild-type growth under double-strand break conditions (Fig. S1A), and expression of the fusion protein was confirmed by immunoblotting (Fig. S1B). We found that in most cells exhibiting RecA filament translocation, RecN colocalized with the filament along its length, occupying only a fraction of its area (Fig. 1E,F, S2A–D, S3A–C). RecN adopted two distinct localizations: (a) one or more discrete foci distributed along the RecA filament, or (b) an extended localization in which individual puncta could no longer be resolved (Fig. 1G, S3D). RecN rapidly interconverted between these states, with individual states persisting for approximately 5 s (Fig. S3E,F). Overall, RecN remained associated with the RecA filament for ∼80% of the duration of a traversal (Fig. S3D-F), interrupted by brief periods in which RecN fluorescence became diffuse (Fig. S3F).

RecN association with RecA was closely coupled to filament dynamics. We quantified frame-to-frame displacement of the RecA filament centroid together with changes in filament length during individual traversals. RecA displacement was significantly greater during periods of RecN association than during periods in which RecN was delocalized (Fig. 1H,I). Frames in which RecN was associated with the filament were also enriched for changes in filament length, whereas loss of detectable RecN localization was associated with an increased frequency of filament stalling (Fig. 1H,I). Similar RecN localization dynamics were observed after DSB in cells expressing RecN-YFP alone (Fig. S1C,D), whereas free YFP remained diffusely distributed throughout the cytoplasm (Fig. S1E,F). Thus, RecN localization is dynamically coupled to RecA filament movement during homology search.

Both RecN dynamics and RecA filament movement required RecN ATPase activity. An ATPase defective Walker-A mutant RecN(K35A), remained associated with RecA but resulted in an immobile RecA filament as well as sensitivity to DSB-inducing conditions (Fig. S4A-C). This separation of localization from movement suggests that RecN can bind RecA independently of productive ATPase cycling, whereas nucleotide-dependent conformational changes likely are required to generate filament motion. Together, these results indicate that RecN physically associates with RecA filaments and that its ATPase activity is required for their translocation.

We next estimated the stoichiometry of RecN molecules associated with a RecA filament by carrying out stepwise photobleaching measurements of single free YFP molecules (Fig. S5D,E), and RecN molecules within a localization (Fig. 1J,K, S5A–C). We observed a broad distribution of the number of RecN molecules associated with the RecA filament, with an average of ∼20 molecules per filament (Fig. 1L). Across the range of filament lengths during a translocation within a cell, fluorescence intensity measurements of RecN in extended localization, multiple foci or single foci states were comparable (Fig. S5F–H), suggesting the association of RecN with RecA filaments is independent of the conformation of the latter.

These observations present a mechanical puzzle. Approximately 20 RecNs dynamically associate at multiple positions along a micron-scale RecA filament, and loss of RecN or its ATPase activity disrupts productive translocation. How can this generate persistent movement of the entire filament through the densely packed chromosome?

RecN belongs to the SMC family of ATPases, whose members, including condensins and cohesins, use ATP-driven conformational cycles to engage and translocate DNA (*24–26*). RecN shares the characteristic SMC architecture, comprising coiled-coil arms connecting a hinge domain to paired Walker A/B ATPase head domains (*21*). Biochemically, RecN displays ATP-dependent DNA binding (*27*), can topologically engage DNA, and its ATPase activity is stimulated by dsDNA with further enhancement under RecA-dependent strand-invasion conditions (*27–29*). Based on these parallels, and together with our observation that RecN dynamically associates with moving RecA filaments, we propose that RecN functions as a filament-associated DNA motor that pushes against the surrounding chromosomal DNA and thus propels the filament through the nucleoid (Fig. 1M).

### A minimal RecN motor model reproduces RecA filament translocation

To test the hypothesis that RecN acts as a DNA motor, we asked what minimal motor cycle could account for the observed RecA filament translocations. Inspired by conformational cycles proposed for other SMC complexes (*25*), we formulated a minimal four-step cycle (Fig. 2A) based on three assumptions: (a) RecN undergoes ATP-driven conformational changes that generate mechanical force, (b) these conformational transitions are coupled to the binding and release of chromosomal DNA, and (c) oriented binding to the structurally polar RecA filament sets the direction of force along the filament axis. In each cycle, a filament-bound RecN engages a nearby strand of chromosomal DNA, exerts a backward-directed force on that DNA strand, and a reciprocal forward-directed force on the filament. Repeated RecN cycles could therefore reposition the filament through the nucleoid during homology search.

**Fig 2:**
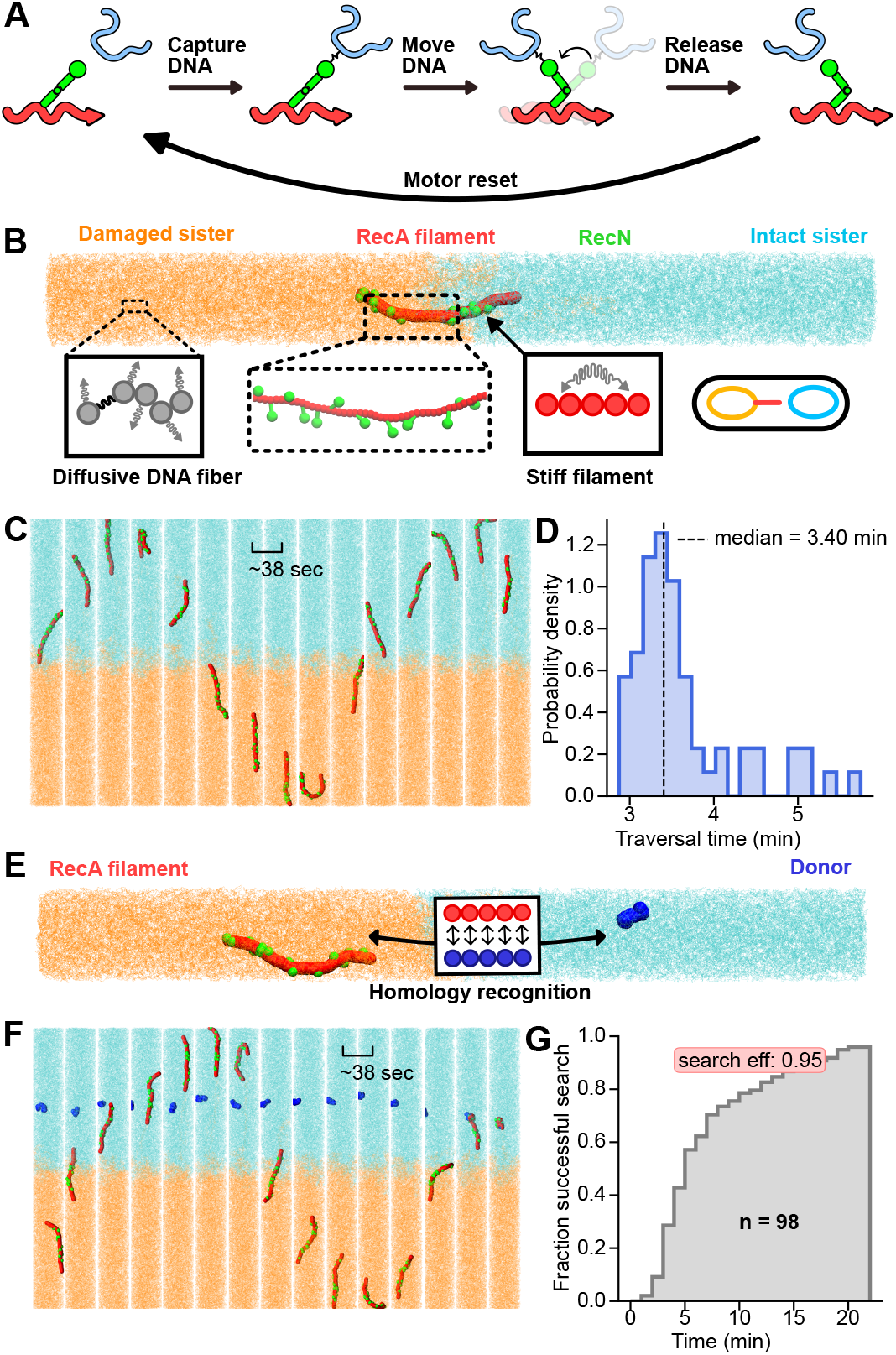
A RecN motor model generates RecA filament translocation and efficient homology search. **A**) Simplified proposed 4-step RecN motor with DNA capture, displacement, release, and reset steps shown. **B)** Polymer simulation model for *C. crescentus* cell, with RecA filament and RecN particles highlighted in red and green color respectively, intact and damaged chromosomes are highlighted in cyan and orange color respectively. The length of the cell is 5 µm with diameter of 0.6µm. Lower left inset shows the diffusive behavior of the coarse-grained DNA, second inset highlights the RecA-RecN assembly, where RecNs are distributed uniformly on the RecA filament, third inset shows the restricted bending motion of the RecA filament to maintain the stiffness, and the right most inset shows the configuration of the chromosome at the DSB site, where the two DNA ends flanking the DSB are attached to the filament end called the tail, in a Pendant configuration (for details see Materials and methods). **C)** Representative simulated trajectory of RecA filament cell pole-to-pole traversals mediated via RecN motor action, successive displayed snapshots are separated by approximately 38 s. **D)** Distribution of the complete traversal time (from one cell pole to another), measured from a total of 61 traversals across 20 trajectories, with median traversal time of 3.4 minutes, highlighted with dashed line. **E)** Polymer simulation model with filament-donor homology recognition implemented as described in Materials and methods, with RecA filament and donor highlighted in red and dark blue color, respectively. **F)** Representative simulated trajectory highlighting successful donor capture by RecA filament after multiple traversals, successive displayed snapshots are separated by approximately 38 s. **G)** Cumulative fraction of simulation trajectories in which the RecA filament captured the donor, plotted against search time (n = 98 trajectories). Search efficiency is defined as the fraction of trajectories achieving donor capture within 20 min.

To test whether this mechanism could quantitatively account for the observed filament dynamics, we built a coarse-grained polymer simulation (Fig. 2B). We modeled the genome of a pre-divisional *C. crescentus* cell as two polymer chains of approximately 135,000 particles each, representing the ∼4 Mb sister chromatids, confined within a cylinder and segregated into opposite cell halves. One chain contained a double-strand break, with the RecA filament modelled as a stiff chain at the break site (Fig. 2B) and the other side of the break attached to the base of the filament (Fig. 2B, bottom right). Geometric parameters, including DNA density, filament dimensions and cell shape, were set to match known values for *C. crescentus*, and the simulation timescale was calibrated against published experimental measurements of bacterial chromosome dynamics (for details see Materials and methods).

We introduced RecN as active particles bound at random positions along the filament, each going independently and asynchronously through the four-step conformational cycle (Fig. 2A): (i) extending towards the filament tip, (ii) binding a spatially proximal strand of chromosomal DNA, (iii) retracting, and (iv) releasing the DNA. Because retraction occurs while DNA is bound, each cycle pulls the engaged DNA strand backwards and drives the filament forwards. Two of the three RecN parameters were fixed externally: their number (∼20; Fig. 1L) and the work performed per cycle (∼2 ATP at ∼25% efficiency; see Materials and methods). The cycling frequency was calibrated to match the observed traversal speed, yielding a value of ∼23 s⁻¹ (and it could potentially be as low as 6 s⁻¹ without major loss in filament speed and stability, see Fig. S6N–R, and Materials and methods).

The model reproduced the directionally stable pole-to-pole translocations observed experimentally, including rare mid-cell reversals as well as turnarounds at the cell poles (Fig. 2C, S7A). Persistent filament translocation was robust to perturbations in RecN amount, cycling kinetics, and filament length (Fig. S6). Simulated traversals took 3-4 min per cell length, corresponding to a speed of ∼1.2–1.6 µm min^-1^ (Fig. 2D, S6H,I), consistent with the filament speed measured in *C. crescentus* (*30*). Thus, a small number of RecN motors operating with realistic force and cycling parameters are sufficient to reproduce the directional pole-to-pole movement of RecA filaments observed in *C. crescentus*.

### Motor-driven translocations enable efficient homology search

We next asked whether RecN-driven filament translocations are sufficient to locate the homologous repair template on the sister chromosome. To represent the ability of RecA to rapidly interrogate and identify complementary sequences upon contact, we marked a short 2-kb segment on the intact sister chromosome as the repair template and introduced short-range binding between corresponding filament and template particles (Fig. 2E, S8A; Materials and methods). Assuming recognition is fast relative to the three-dimensional search, we use this simulation to test whether RecN-driven transport is sufficient to bring the filament into proximity with its target (*4*).

Under these conditions, we observed that RecA filaments robustly discovered the homologous repair template, with more than 90% of simulated cells locating the target within 20 min, and 2-3 traversals (Fig. 2F,G, S8B,C). This timescale is consistent with the ∼30 min search time observed experimentally in *C. crescentus* (*18*, *30*). When RecN activity was removed and filaments were allowed to move only through passive diffusion, mimicking the Δ*recN* condition, target capture was negligible over the same time window (Fig. S6H, S7B, S8D). This provides a mechanistic explanation for the severe repair defect observed in Δ*recN* cells.

Our hypothesis proposes that homology search emerges from the mechanical coupling of three players: the RecN motors, the RecA filament, and the chromosomal medium in which the motion takes place. Below, we use our model to dissect this interplay and understand the mechanistic underpinnings of persistent, directional mobility, as well as the constraints imposed on these players and their interactions.

### Filament stiffness enables directionally stable motion

Our motor model reproduces the striking directional persistence of RecA filament motion, with filaments frequently traversing the full cell length without reversing (Fig. 2C, S6K, S7A). Conventional motors such as kinesins and myosins achieve such persistence by moving along stiff, directionally organized tracks, whereas RecN engages flexible chromosomal DNA with locally varying orientations (*31–34*). The DNA track itself therefore cannot explain persistent RecA motion, raising the question of how directional movement emerges from these heterogeneous interactions.

We considered whether this persistent motion instead arises from the physical properties of the RecA filament. RecA filaments have persistence lengths of approximately 1 µm (*8*, *35*), comparable to their contour length in *C. crescentus*, and are therefore expected to remain approximately straight over their length. This rigidity has previously been proposed to accelerate homology search by allowing filaments to extend across the cell (*13*, *15*). We asked whether this property could instead provide a stable axis along which RecN-generated forces can act.

We therefore varied the persistence length of the RecA filament in our simulations while keeping the number and activity of RecN motors fixed. The default persistence length of 1 µm, based on in vitro measurements of ATP-bound RecA filaments, resulted in complete cell traversals in ∼50% of attempts (Fig. 3A). Lowering the persistence length fourfold to values observed for ADP-bound RecA (8) increased mid-cell reversals without affecting the instantaneous velocity, and reduced search efficiency to approximately 74% (Fig. 3A–D, S9A). Conversely, doubling the persistence length to 2.0 µm (as observed in ATPγS-treated RecA filaments in vitro (*8*)) almost completely suppressed mid-cell reversals, but had only a minor effect on the search dynamics (Fig. 3A,C). Further reductions in filament stiffness well below its contour length (l_p_ = 50 nm or 100 nm) led to its apparent coiling and a corresponding decrease in instantaneous filament speed (Fig. 3B, S9A,B). Together, these simulations suggest that RecA filament stiffness facilitates RecN-driven homology search in two distinct ways: by (a) coordinating the direction of forces generated by individual RecN motors along the filament and thus increasing their combined efficiency, and (b) stabilizing filament direction over time and thus enabling persistent whole-cell traversals (Fig. S9C).

**Fig 3:**
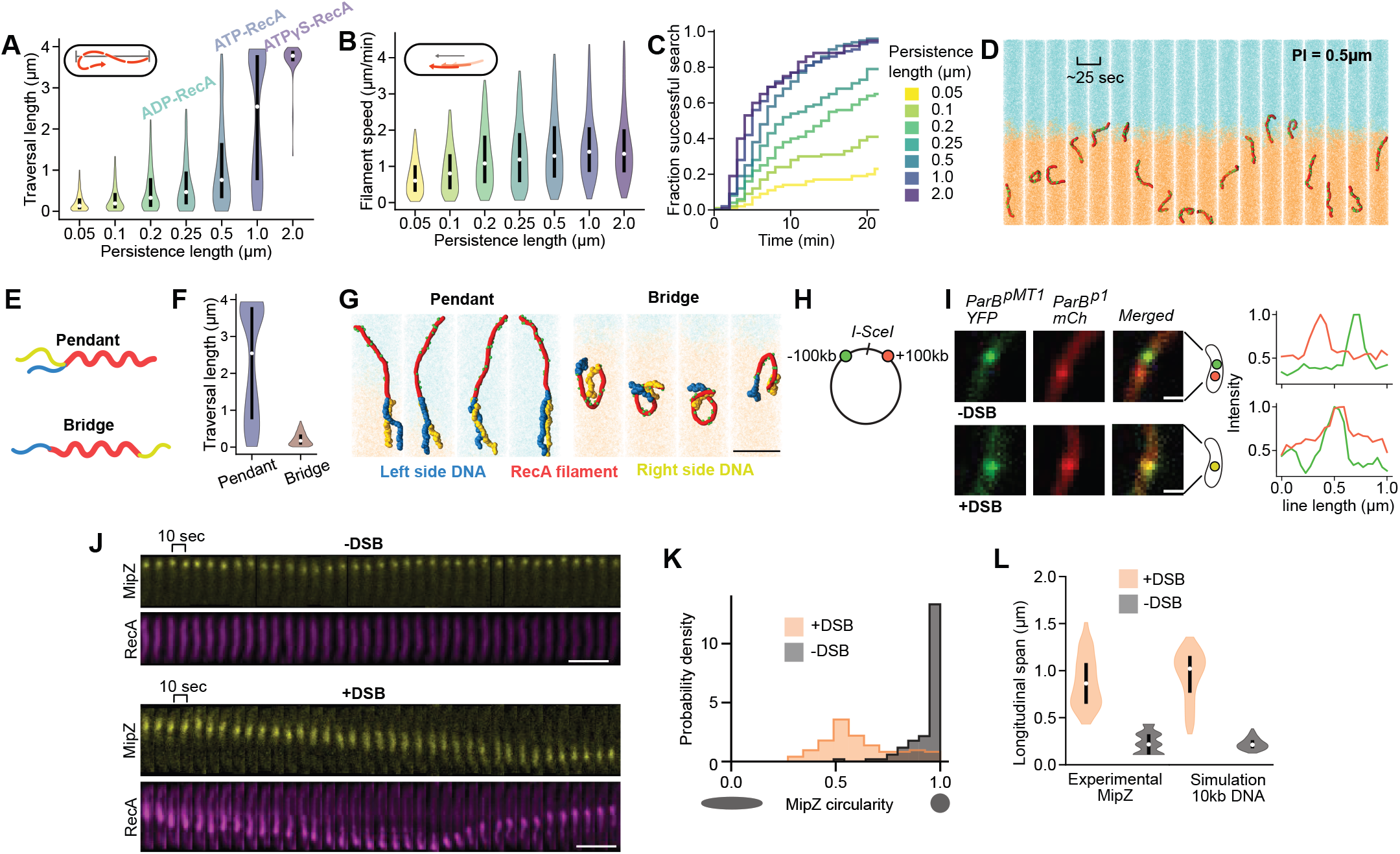
Filament stiffness and DNA-end attachment geometry govern directional RecA motion. **A**) Distribution of traversal length of the RecA filament with varied filament stiffness with all other parameters held constant (pooled across 20 simulation trajectories for each filament stiffness), traversal length is measured as the displacement along the long axis of the cell made by the filament centroid before reversing its direction along the long axis of the cell, as highlighted in the inset, for details see Materials and methods. The labels highlight the in-vitro reported persistence length for different RecA filament forms with ATP, ADP, and ATPγS (*8*). **B)** Distribution of frame-to-frame absolute longitudinal speeds of the RecA filament centroid, pooled across 20 simulation trajectories for each filament stiffness. Speeds were calculated as the absolute change in centroid position along the cell’s long axis divided by the elapsed time, using a 200-frame segment beginning at frame 30 of each trajectory. **C)** Cumulative fraction of simulation trajectories in which the RecA filament captured the donor, plotted against search time for different filament persistence lengths. The 20 min search efficiency is 0.19, 0.40, 0.63, 0.74, 0.97, 0.95, and 0.94 for persistence lengths of 0.05, 0.1, 0.2, 0.25, 0.5, 1.0, and 2.0 µm, respectively (n = 100, 98, 98, 98, 98, 98, and 100 trajectories). **D)** Representative simulated trajectory of a RecA filament with a persistence length of 0.5 µm, showing reversals before reaching a cell pole, successive displayed snapshots are separated by approximately 25 s. **E)** Illustration of the RecA filament – DNA conformation at the DSB site, two possible conformations are: Pendant – when the two DNA ends flanking the DSB are attached to the tail of the filament, and, Bridge – when two ends are attached to the two opposite ends of the filament. **F)** Distribution of traversal length of the RecA filament in Pendant and Bridge filament conformation (pooled across 20 simulation trajectories for each). **G)** Representative simulation snapshots showing the motion of the two DNA flanks adjacent to the DSB in the Pendant and Bridge configurations. The RecA filament is shown in red, and the left and right DNA flanks in blue and yellow, respectively. Flanking DNA segments are highlighted against the remaining chromosome to visualize their relative positions during filament motion. Scale bar, 0.5 µm. **H)** Schematic representation of chromosomal loci marked with YFP (–100kb, green) and mCherry (+100kb, red) from the break site. **I)** Representative images of individual markers and overlap along with individual intensity profiles obtained along a 1 µm line drawn across both localizations. X axis is line length and y axis is intensity of individual markers normalized to total cell intensity (Green-ParB-pMT1-YFP and Red-ParB-P1-mCherry). **J)** Representative montage of MipZ-mCherry (yellow) and RecA-YFP (magenta) in the absence (top) and presence (bottom) of DSB (imaging interval-10 seconds). **K)** Distribution of circularity of a mobile MipZ localization in the presence (+DSB, orange) and absence (-DSB, grey) of DSB (n = 100 data points pooled from three independent repeats). Circularity was measured in ImageJ from manually outlined localization ROIs, with values approaching 1 indicating more circular shapes, for details see Materials and methods. **L)** Longitudinal span of MipZ loci in experiments (n = at least 260 data points pooled from three independent repeats) and 10kb DNA segment adjacent to the RecA filament (on one side of the break) in simulations (n = 20 trajectories), in damaged (orange) and undamaged (grey) conditions. Longitudinal span is measured as the length of the projection of the DNA segment across the long axis of the cell. For panels A, B, F, and L, measurements were restricted to configurations in which the filament centroid was at least 0.5 µm from either cell pole to minimize pole effects. Violin plots display the central 95% of observations (2.5th-97.5th percentiles), with tails omitted for visual clarity. White points indicate medians, and thick black bars indicate interquartile ranges. Summary statistics were calculated from all eligible observations before percentile trimming for display.

### Directional filament motion requires a pendant architecture

Directional persistence should depend not only on how motor-generated forces are integrated along the RecA filament, but also on how the filament interacts with chromosomal DNA immediately attached at the break site. The architecture of this attachment is an open question: RecA is consistently observed in vivo as a single extended structure (*13*, *15*, *18*), even though a DSB produces two resected DNA ends (*36*, *37*). If the visible structure comprises two aligned RecA filaments, one assembled on each resected end, two architectures are possible: a pendant configuration, in which parallel alignment places both chromosomal arms at one end of the structure, or a bridge configuration, in which antiparallel alignment places the arms at opposite ends (Fig. 3E).

The simulations described in all preceding sections represented the proposed two-filament structure as the pendant. We therefore asked whether the persistent directional motion would emerge in the alternative bridge architecture as well. In this architecture, the filament no longer underwent directional pole-to-pole traversals but followed persistent circular trajectories (Fig. 3F, S9D).

This role of the attachment architecture and its effect on filament motion can be understood mechanically: as the filament translocates, trailing DNA extends beyond equilibrium size and exerts an entropic restoring force (*38*). In the pendant conformation, this force acts at the trailing end, opposing the filament’s motion (Fig. 3G). In the bridge conformation, the additional leading attachment deflects its tip and thus diverts its path (Fig. 3G, S9E). Thus, persistent translocation requires that both chromosomal arms trail behind the same end of the filament.

To test whether the DSB-flanking chromosomal regions remain spatially coupled in vivo, we tracked orthogonal *parS*/ParB reporters positioned at matched sites 100 kb on either side of the break (Fig. 3H). DSB induction markedly reduced the separation between the two reporters, with instances where the markers localize within the same diffraction-limited region (Fig. 3I). These observations are consistent with a pendant-like architecture in which the two DSB-proximal chromosomal arms are spatially associated.

### Filament motion deforms trailing chromosomal segment

We next asked how strongly such trailing DNA resists filament motion. In simulations, detaching the RecA filament from chromosomal DNA dramatically increased filament velocity and produced nearly ballistic motion, whereas increasing solvent friction tenfold had little effect (Fig. S9F). We estimated the force imposed by dragged DNA onto the filaments to be around ∼0.8 pN (Fig. S9G, Materials and methods), only slightly lower than the stalling force produced by RecNs of ∼1.2 pN (Fig. S9H, Materials and methods). These results predict that the viscoelastic drag imposed by the chromosomal DNA attached to the filament is the dominant resistance to filament translocation.

Our model thus predicts that filament translocation deforms attached chromosomal DNA, which in turn resists filament’s motion. To test this in vivo, we used MipZ-mCherry as an indirect reporter of DNA surrounding a parS site 30 kb from the DSB. MipZ localization is nucleated by ParB at parS and extends through interactions with the surrounding chromosome (*39*, *40*). Without a DSB, MipZ formed a compact, approximately circular focus ∼0.22 µm across; following DSB induction, it extended ∼0.9 µm behind moving RecA filaments (Fig. 3J–L). Excitingly, in our simulations, a 10-kb DSB-proximal DNA segment showed a similar degree of extension (∼1.0 µm, Fig. 3L). Given this amount of extension, we estimate that the MipZ marked segment experiences at least 0.4 pN of stretching force (see Materials and methods), consistent with the estimates obtained above in simulations, as well as ∼1pN viscoelastic force response measured in eukaryotic genomes in vivo (*41*).

Together, our results suggest that directional filament motion emerges from a balance between the collective RecN-generated forces, integrated along a stiff RecA filament, and opposing the viscoelastic load imposed by the attached chromosomal DNA.

### The RecA filament explores the nucleoid interior

Having established that filament traversals along the cell length drive homology search, we next asked how broadly the filament samples the nucleoid cross-section and how this sampling affects target capture. Previous imaging in *E. coli* has suggested two alternatives for cross-sectional positioning of RecA: exploration of the nucleoid volume (*13*) or enrichment at the cell periphery (*14*). To distinguish between these possibilities in our system and characterize filament dynamics across the nucleoid cross-section, we used three complementary imaging approaches. Projection of RecA fluorescence along the short cell axis yielded a bell-shaped profile centred near the midline, inconsistent with peripheral confinement (Fig. S10A,B). Three-dimensional imaging confirmed that RecA signal was distributed across the radial cross-section of the cell (Fig. S10C,D). Paired epifluorescence and Total Internal Reflection of Fluorescence (TIRF) microscopy showed individual filaments transiently entering and leaving the ∼100 nm TIRF field during traversals while remaining continuously visible in epifluorescence (Fig. S10E,F). Together, these observations indicate that translocating RecA filaments dynamically explore the nucleoid interior rather than being confined to the cell periphery.

Large macromolecular assemblies lacking DNA affinity tend to be excluded from the bacterial nucleoid (*42*), whereas DNA-binding proteins are enriched within it through transient chromosomal contacts (*43*). Thus, to draw the RecA filament into the nucleoid, all our simulations assumed weak attraction between RecA and chromosomal DNA (see Materials and methods; Fig. S10G). With this, simulated filaments occupied the nucleoid interior while making transient excursions toward the periphery, consistent with the experimental observations (Fig. S10H,I). Removing the attraction confined the filament to the cell boundary and reduced the robustness of the search, delaying 90% completion almost two-fold (Fig. S10J). Our model thus predicts that efficient search requires both filament stiffness to coordinate motor-driven translocation and affinity for chromosomal DNA to maintain access to the nucleoid interior.

Building on the filament properties established above, we distilled the proposed search mechanism into a minimal analytical model (Fig. S10K; see Materials and methods). Because each traversal covers the full cell length, the encounter reduces to a two-dimensional problem: whether the filament passes close enough to the target for capture. The effective capture range is determined by spatial extent of the homologous target, and is broadened by its subdiffusive motion (*44*, *45*), giving a capture probability of 0.2-0.25 per traversal (see Materials and methods). The target is therefore found within approximately four traversals, or 15-20 min, in quantitative agreement with the polymer simulations and consistent with the experimentally observed repair kinetics in *C. crescentus* (*18*).

### Motor-driven filament dynamics provide a broadly applicable model for bacterial homology search

We next asked whether the same mechanism for homology search could extend to other bacteria. In *E. coli*, efficient search has been proposed to arise from cell-spanning RecA filaments that reduce the problem to diffusion of the homologous target across the narrow radial dimension of the cell, a mechanism termed reduced dimensionality (*13*). We therefore used our simulations to compare the feasibility of reduced-dimensionality and motor-driven search within the same physical framework.

To implement the reduced-dimensionality model, we adjusted filament length, genome length, cell geometry and time scales in our simulations to match those of an *E. coli* cell (see Materials and methods, Fig. S11A). Under these conditions, target capture remained limited, with only ∼40% of searches succeeding within 20 min of simulated time (Fig. S11B). Individual simulation trajectories revealed that filaments rarely extend along the entire cell, despite being stiff and sufficiently long (Fig. S11C,D), thus violating the central requirement of the reduced-dimensionality model. Search remained inefficient when we extended simulations to 1h (Fig. S11B), increased the filament persistence length to 2 µm (Fig. S11E–G), or explicitly incorporated expansion-shrinkage cycles previously proposed for Rad51 filaments in yeast (Fig. S11H–J). In contrast, artificially forcing the filament into an extended cell-long configuration resulted in rapid and robust target capture (Fig. S11K,L). Thus, reduced dimensionality may in principle be sufficient for efficient search, but requires an additional mechanism to drive filament extension.

We therefore asked whether RecN could provide such a mechanism in *E. coli*. As in *C. crescentus*, RecN is essential for efficient DSB repair in *E. coli* and has been shown to physically interact with RecA (*22*, *46–50*). Gynnå et al. further showed that the RecA filament dynamics observed in *E. coli* depend on RecN (*51*). These observations raise the possibility that RecN also contributes to active RecA filament dynamics in *E. coli*.

To assess this, we introduced 20 RecN motors into our *E. coli* model. RecN-driven motion generated full cell-length filament extension, beyond that produced by equilibrium filament behaviour alone (Fig. 4A). These extended filaments also underwent pole-to-pole translocations, reminiscent of the original experimental observations in *E. coli* (*13*). Because the longer filaments themselves spanned much of the cell, these movements were less obvious, compared to that in *C. crescentus*. This filament extension and motion resulted in rapid and robust homology search, with approximately 95% of simulations successfully locating the target within 10 min (Fig. 4B). Thus, the same motor-driven mechanism that produces pole-to-pole translocation in *C. crescentus* can also generate the cell-spanning filament dynamics associated with rapid homology search in *E. coli*.

**Fig 4:**
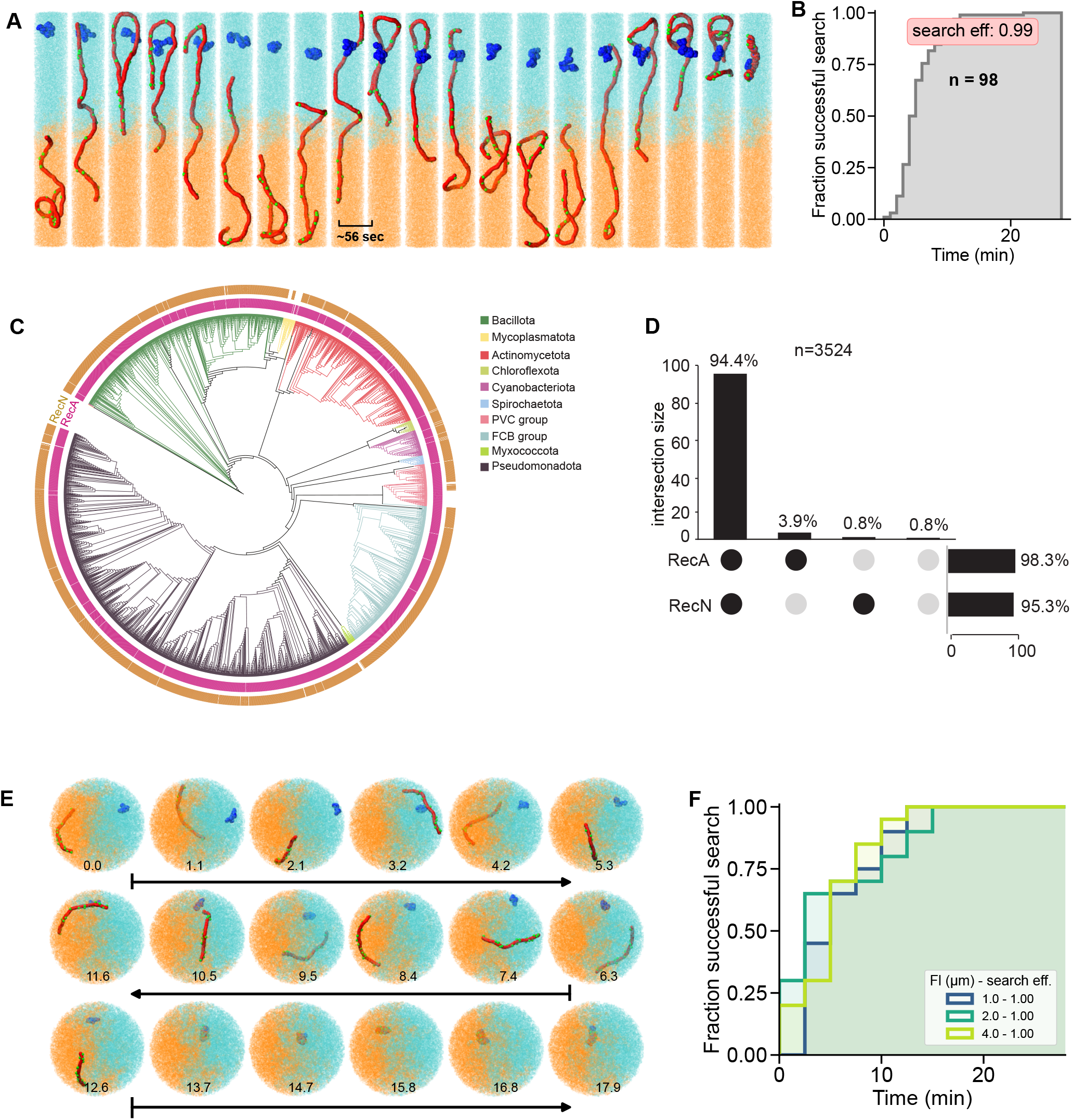
RecN-driven homology search in alternative cell geometries and broad RecA-RecN co-occurrence. **A**) Representative simulated trajectory of 4 µm long RecA filament undergoing cell length extension and pole-to-pole traversals driven by RecN motor action in *E. coli* parameterized simulations (cell length and diameter are 4 and 0.6 µm, respectively), highlighting successful donor capture, successive displayed snapshots are separated by approximately 56 s. **B)** Cumulative fraction of simulation trajectories in which the RecA filament captured the donor, plotted against search time for *E. coli* parameterized simulations with RecN motors (n = 98). The inset reports 20 min search efficiency. **C)** Phylogenetic distribution at the genus level of RecA (magenta) and RecN (orange) proteins across the genomes of 10 bacterial phyla. Presence/absence shown on a 16S rRNA-based phylogenetic tree of bacterial genomes. **D)** UpSet plot showing co-occurrence of RecA and RecN across 3524 bacterial genomes. **E)** Representative simulated trajectory for a spherical confinement (diameter = 1.4 µm) model parameterized from the *C. crescentus* simulations, showing a trajectory with successful donor capture by RecA filament with persistence length of 1 µm. Successive displayed snapshots are separated by approximately 1.1 min. **F)** Cumulative fraction of simulation trajectories in which the RecA filament captured the donor, plotted against search time for spherical *C. crescentus* cells with RecN motors, for 3 different fixed filament lengths, 1, 2, and 4 µm (n = 20 each). The inset reports 20 min search efficiency.

The ability of the same motor-driven mechanism to account for homology search in evolutionarily distant bacteria prompted us to ask how broadly this strategy might apply across the bacterial kingdom. RecA is near-universally conserved across bacteria, whereas the evolutionary distribution of RecN has been less extensively characterized. We therefore analysed RecN conservation across 3524 bacterial species spanning 38 phyla (Fig. S12, Table S1). RecN was conserved across ∼95% of this phylogenetically diverse dataset, consistent with previous comparative analyses (*52*) (Fig. 4C,D). This is consistent with recent evidence for species-specific coevolution of RecA and RecN, which constrains the functional compatibility of heterologous RecA-RecN pairs (*53*).

This conservation extends across bacteria with widely differing cellular geometries (Fig. 4C)(*54*). We therefore asked whether motor-driven homology search depends on the rod-shaped geometry considered thus far. In particular, spherical cells lack a defined long cell axis and cell poles, raising the question of whether the advantages of directional motor-driven translocation would be retained. To test this, we modified the *C. crescentus* simulation by changing the confining cell geometry to a sphere of diameter 1.4 µm while keeping the remaining parameters fixed. Surprisingly, motor-driven search remained highly efficient, with >90% of searches completed within 20 min (Fig. 4E,F). In contrast, implementations of the reduced-dimensionality or filament expansion-shrinkage models under the same spherical geometry resulted in reduced search efficiencies of 30% and 43%, respectively (Fig. S13B–E). Together, our results suggest that RecN-driven active homology search may be a common mechanism for bacterial recombination.

## Discussion

Homology search poses two distinct physical problems: bringing the searching nucleoprotein filament into contact with the target donor and recognition of the homologous sequence. The molecular basis of homology recognition by RecA and Rad51 has been extensively characterized, but how a filament explores a chromosome on cellular length scales remains less clear. Our results identify an active solution to the search problem. RecN associates with RecA filaments and, through its ATPase and DNA binding activities, drives their large-scale repositioning through the nucleoid. A coarse-grained physical model shows that a small number of RecN motors is sufficient to generate the observed filament dynamics and that this motion markedly accelerates target discovery in bacteria with different geometries. We therefore propose that active transport of the homology-recognition filament is a central component of bacterial homology search.

Our RecN motor hypothesis puts forward a novel principle of cytoplasmic cargo-carrying in bacteria. It predicts that RecN undergoes conformational changes that are coupled to DNA binding and ATP hydrolysis, which together generate force. Considering the conserved architectural principles shared between RecN and other SMC complexes, we anticipate that its enzymatic cycle mirrors the conformational transitions proposed for both bacterial and eukaryotic condensins and cohesins. We propose RecN as a new model for SMC complexes, whose simpler structure and activity can enable clear dissection of their mechanochemical cycle. Our observations further suggest that RecN activity is intricately linked with its cargo, the RecA nucleoprotein filament. This co-dependence of RecA and RecN highlights the requirement to study these proteins together as a homology search complex.

More broadly, the decomposition of homology search into target discovery and homology recognition helps reconcile several proposed mechanisms that have previously been treated as competitive. Target diffusion (*10–12*) contributes to encounter rates, while filament extension (*13*) and reorientation (*15*) increase the amount of DNA around the initial location of the break that can be interrogated at any instant. None of these mechanisms, however, permits rapid interrogation of the entire genome. Motor-driven motion provides this additional step. By carrying the homology-sampling filament through successive regions of the chromosome, RecN activity expands the spatial range over which local RecA-mediated recognition can operate. The contribution of the different mechanisms may vary between organisms, depending on the constraints and requirements imposed by molecular and 3D architecture of chromosomes in a given organism and specific evolutionary trajectory of recombination machinery.

## Materials and methods

### Bacterial Strains and Growth Conditions

Details of strains, plasmids and oligonucleotides used in the study are provided in the supplementary tables (Tables S2–S4). Chromosomal modifications, such as integration of fluorescent markers were performed using the two-step recombination method or with vectors described previously (*18*). Caulobacter cultures were grown at 30 °C in peptone yeast extract and supplemented with antibiotics at appropriate concentrations. When growing strains with dnaA under an isopropyl-β-D-thiogalactopyranoside (IPTG)-inducible promoter, liquid media was supplemented with 0.5 mM IPTG and solid media with 1 mM IPTG. For synchronization experiments, Caulobacter cultures were grown until mid-log phase and synchronization protocols were followed as previously described (*55*). Protocols used for isolating non-replicating pre-divisional cells and non-replicating swarmer cells (*55*) are briefly described here. For isolation of non-replicating swarmer cells, cultures were grown until mid-log phase in media supplemented with IPTG. Cells were then depleted for DnaA by washing off the inducer and were grown in the absence of IPTG for one generation. This was followed by synchronization and isolation of swarmer cells. These cells were resuspended in media without IPTG and used for DSB induction experiments. For isolation of non-replicating pre-divisional cells, cultures were grown until mid-log phase in media supplemented with IPTG. Cells were then synchronized and swarmer cells isolated were then released into media lacking IPTG. Cells were then depleted for DnaA by washing off the inducer and grown in the absence of IPTG for one generation. Cell division was blocked via addition of 35 μg/mL cephalexin and these non-replicating pre-divisional cells were further used for DSB induction experiments. RecA-YFP was induced using 0.03% xylose 90 min and RecA-mCh was induced 60 min prior to imaging, and ParB-YFP was induced using 0.3% xylose 3 hours prior to imaging and DSB was induced using 2µM vanillate 15 minutes (non-replicating pre-divisional cells) and 100 µM vanillate 30 minutes (non-replicating swarmer cells) prior to imaging.

### Survival assay

Overnight cultures of Caulobacter strains were back-diluted to O.D600 0.1. The cultures were incubated at 30 °C for 3 hours. All cultures were then normalized to 0.3 O.D600 and serially diluted in ten-fold increments (10^-1^ –10^-8^). 6μl of each dilution was spotted on PYE plates containing appropriate chemicals (DNA damaging agents/antibiotics/inducer). The plates were incubated at 30 °C for 48 hours post which survival of the respective strains was determined by counting the number of spots.

### Western blot

Western blotting was performed as mentioned in a previous study (*18*). Overnight cultures were diluted to O.D600 of 0.025 and allowed to grow for at least 2 generations. At O.D600 0.1, sample was harvested (-DSB) and 500 µM vanillate was added to the rest of the culture to induce double strand breaks. +DSB samples were collected 1.5 hours after induction. Pellets were resuspended in 100μL of 1× sample buffer (for 4× sample buffer: 500 mM Tris-HCl [pH 6.8], 8% SDS,40% glycerol, bromophenol blue) with 4% (vol/vol) β-mercaptoethanol. Cell lysis was induced by heating at 95 °C with intermittent vortexing. Equal volumes of samples were loaded on 12% polyacrylamide gels. Wet transfer was used to blot proteins on a PVDF membrane. Post-transfer, 5% non-fat milk in TBS-T was used for blocking. Anti-GFP (1:5,000; Abcam) and anti-RpoA (1:5,000; Biolegend) antibodies reconstituted in 3% non-fat milk in TBS-T were used for probing. Appropriate HRP-conjugated secondary antibodies (1:5,000) were reconstituted in 0.3% non-fat milk in TBS-T and used. Blots were developed using SuperSignal West PICO PLUS. RpoA was used as loading control.

### Fluorescence microscopy

For time course imaging, 1mL of culture was aliquoted at various time points, pelleted and resuspended in appropriate volume of growth media. 2μL of the resuspended cells were spotted on 1% agarose (Invitrogen ultrapure) pads and imaged. For time lapse microscopy, non-replicating swarmer cells or pre-divisional cells were isolated as previously described (*18*, *55*) and spotted on 1.5% low melting (GTG) agarose pads prepared in peptone yeast extract and supplemented with vanillate, xylose and norfloxacin, cephalexin in appropriate concentrations as required and imaged using glass bottom petri dishes. Imaging was done on Nikon Eclipse Ti2 inverted wide-field microscope equipped with a motorized XY stage, using a plan apochromat 60X/1.4 oil immersion objective and illumination from pE4000 light source (CoolLED). Image capture was performed by Hamamatsu Orca Flash 4 camera using Nikon’s NIS Elements software. Infrared based perfect focusing system ensured maintenance of focus during time lapse imaging. Images were acquired every 5s, 10s, 2min, 5min as indicated in the figure legends. RecA-YFP, RecN-YFP ParB-YFP were imaged using an exposure time of 400ms at the excitation wavelength of 490nm. RecA-mCh was imaged using an exposure time of 500ms at the excitation wavelength 550nm. MipZ-mCh was imaged using an exposure time of 100ms at the excitation wavelength 550nm.

For TIRF imaging, non-replicating swarmer cells were isolated as previously described (*18*, *55*) and spotted on 1.5% low melting (GTG) agarose pads prepared in minimal media (1X M2G) and supplemented with vanillate and xylose in appropriate concentrations and imaged using glass bottom petri dishes. Imaging was performed on Nikon Eclipse Ti2 inverted microscope equipped with a motorized XY stage, using a plan apochromat 100X/1.49 oil immersion TIRF objective and Omicron laser as illumination source. The evanescent field depth was maintained at an optimum of 100nm into the cell. Image capture was performed by Hamamatsu Orca Flash 4 camera using Nikon’s NIS Elements software. Infrared based perfect focusing system ensured maintenance of focus during time lapse imaging. RecA-YFP was sequentially imaged in TIRF and epifluorescence mode at an interval of 2 seconds using 488nm light (at 4% power in software) with an exposure time of 100ms for TIRF and 400ms for epifluorescence at 490nm from CoolLED light source.

Cells expressing freely diffusing cytoplasmic YFP were gently lysed using sonication. Ultracentrifugation was performed to obtain the cytoplasmic fraction containing YFP. 10µl of this was spotted directly on methanol-cleaned glass coverslips and allowed to settle for one hour. YFP particles stuck to glass surface were then imaged on Nikon Eclipse Ti2 inverted microscope equipped with a motorized XY stage, using a plan apochromat 100X/1.49 oil immersion TIRF objective and Omicron laser as illumination source. Image capture was performed by Hamamatsu Orca Flash 4 camera using Nikon’s NIS Elements software. YFP particles stuck to the glass surface were imaged without delay using a 488nm light source (at 20% laser power in software) at an exposure time of 200ms for a duration of 5 minutes. Completely photobleached YFP molecules were used to analyse photobleaching step sizes of YFP. Non-replicating RecN-YFP swarmer cells were isolated as described earlier and spotted after damage induction on low melting agarose pads made with minimal media (1X M2G) and imaged with the same conditions as standardised for cytoplasmic YFP.

3-dimensional imaging was performed on Nikon AX/AX R with NSPARC. Non-replicating swarmer cells were isolated and spotted on 1.5% low melting (GTG) agarose pads prepared in minimal media (1X M2G) and supplemented with vanillate and xylose in appropriate concentrations and imaged using glass bottom petri dishes. Z-stacks of RecA-GFP were obtained using 488nm light (at 4% power in software) with an exposure time of 100ms. Maximum projection of image and subsequent analysis was done on ImageJ.

### Image analysis

Quantitative analysis of fluorescence images was performed on MicrobeJ (*56*), Oufti (*57*) or manually on ImageJ (*58*). All plots were plotted on R (2025.05.0) using the ggplot2 package.

RecA-mCh images were deconvolved using Richardson-Lucy algorithm on Nikon NIS elements for representation purposes only.

Phase image was used to make a segmentation mask on MicrobeJ and this was used to quantify fluorescence channels corresponding to both RecA and RecN. Single cell fluorescence intensity profiles over time were obtained using the ‘demograph’ or ‘kymograph’ functions (Figure 1A–D, Figure S2A,C). Segmentation masks generated were used to obtain pixel position relative to cell length and corresponding intensity (normalized to highest pixel intensity of the whole traversal) for both RecA and RecN. The intensity of RecA was first thresholded based on empirical cumulative distribution function (eCDF) to obtain positions corresponding to RecA localisations in the cell. RecN positions were obtained similarly. The pixel position of RecN was subtracted from the nearest corresponding pixel position of RecA. This was used to generate the colocalization plot between RecA and RecN (Figure S3A,B). Colocalization between RecN and RecA (Figure 1F) were analysed similarly but pixel positions of RecA were subtracted from RecN.

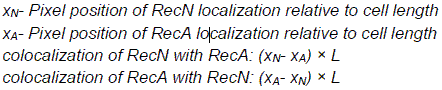

As a control, random pixel positions were generated on R and colocalization of RecN and RecA were computed separately against random positions in the cell.

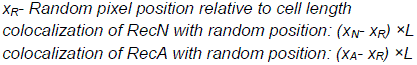

Background subtracted images obtained from ImageJ were used for all quantitative analysis. RecN localizations were classified into three different types manually based on the following criteria:

Diffused-Uniform intensity spread across the cell. Intensity profiles do not show significantly higher intensity regions (at least 3-fold increase when compared to background).

Extended-Elongated localisations seen as high intensity regions (>3-fold increase when compared to background) with a circularity index <0.8

Foci-Single/multiple clear, circular puncta with localized high intensity regions (>3-fold increase when compared to background) and circularity index >0.8

Circularity of cloud and foci RecN localization (in Figure S3D) and MipZ localization under damage and no damage conditions (Figure 3K) were obtained from ‘Measurements’ in ImageJ by manually marking an ROI around respective localization. Circularity is measured as:

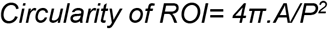

Where A is area and P is perimeter of the ROI.

Relative time of each type of RecN localization (Figure S3F) was computed manually as follows:

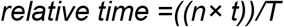

Where n is the number of times each localization appears, t is the imaging interval and T is the total time of traversal.

Dwell time (T) of different types of RecN localization (Figure S3E) and RecA localization at surface (Figure S10F) were obtained manually by noting frame of appearance and disappearance of localization on ImageJ

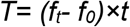

Where *f_t_* is the frame of localization disappearance, *f_0_* is the frame of localization appearance and *t* is the imaging interval.

For fraction area analysis the region of interest (ROI) for RecN localization, RecA filament (Figure S3C) was marked manually on ImageJ and area of ROI was obtained from measurement parameters. In cases where multiple foci of RecN are present, area of RecN localization is the algebraic sum of areas of individual RecN focus. Fraction of area was then computed as shown below:

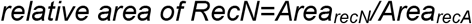

RecN association with changes in RecA filament (Figure 1H) were analysed as follows: Intensities of RecN localization (normalised to total cell intensity) throughout a traversal were obtained from ImageJ by marking ROIs around RecN localization and the cell. Intensities of ‘diffused’ type of RecN are considered zero due to the lack of a defined localization to mark an ROI. In cases where multiple foci are present, intensity of RecN localization is the algebraic sum of intensities of individual RecN focus.

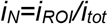

Where, *i_N_* is RecN intensity, *i_ROI_* is the intensity of RecN localization marked as ROI and *i_tot_* is the intensity of the whole cell.

RecA filament dynamics were assessed by two main parameters- centroid steps or change in filament centroid position (Δxc) and change in filament length (l). Briefly, phase images were used to segment single cell time lapses and cell mesh obtained was overlaid on fluorescence images to get pixel values only within the cell. The centroid position (relative to cell length), length, intensity of RecA filament and cell length and total cell intensity was obtained from custom written Matlab(version 2020a) script as described previously (*18*). The change in filament position and length was calculated as the difference in respective parameters between two consecutive frames [n-(n-1)]. This analysis framework has been followed for all quantitation of RecA filament dynamics (Figure 1H,I).

Change in filament centroid position and length for corresponding RecN localization types is calculated as follows:

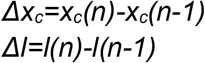

At type of RecN localization at frame(n).

Δxc corresponding to each type of RecN localization were sorted and plotted separately.

### RecN stoichiometry analysis

To estimate YFP step sizes, ROIs were drawn around YFP particles and total intensity over time for each ROI was obtained from ImageJ. Photobleaching intensity traces were plotted on R and the R package ‘StepR’ was used to fit steps into photobleaching traces. With the function stepFit() individual photobleaching events were detected as change points, and plateau levels before and after each jump yielded step sizes. These step sizes were used to generate frequency distribution to estimate mean step size for a single step YFP bleaching event. This value was found to be 420±200 arbitrary intensity units.

The number of RecN molecules in localisation was estimated by drawing an ROI around the localization in the first frame and tracking it over time as mentioned above. RecN-YFP photobleaching step sizes were determined as mentioned above. The intensities of the localisations in the first frame was used to estimate the number of RecN-YFP molecules in the localization as follows:

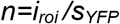

Where *n* is the number of RecN molecules in the localization, *i_roi_* is the total intensity of ROI in the first frame and *s_YFP_* is the YFP step size obtained from YFP photobleaching trace.

The number of RecN molecules in the cell was estimated by tracking whole cell intensity over time as mentioned above. The intensities of the localisations in the first frame was used to estimate the number of RecN-YFP molecules in the cell as follows:

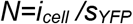

Where *N* is the number of RecN molecules in the cell, *i_cell_* is the total intensity of the cell in the first frame and *s_YFP_* is the YFP step size obtained from YFP photobleaching trace.

Distance between pairs of fluorescent markers were quantified using Fiji (ImageJ). For each cell harbouring parS–ParB sites at defined positions, a segmented line was drawn along the medial cell axis between the centroids of the two fluorescent foci. The Euclidean distance between marker centroids, measured in micrometres, was recorded as inter-loci distance.

### Coarse-grained model for DSB repair in *C. crescentus* cell

We developed a coarse-grained polymer model to investigate RecN-driven RecA filament translocation during homology search in a pre-divisional *C. crescentus* cell containing two chromosomes. The model represented chromosomal DNA and the RecA-ssDNA filament as bead-spring polymers, incorporating filament bending rigidity, steric interactions, transient filament-DNA attraction, and prescribed RecN motor cycles.

#### Simulation framework and units

Simulations were performed in HOOMD-blue v3.7.0 (*59*) using Langevin dynamics with an integration timestep of 0.025, thermal energy kBT = 1, friction coefficient γ = 1, and particle mass = 1 in simulation units. One length unit represented 10 nm, giving a force unit of approximately 0.41 pN at room temperature. Cells were confined by wall interactions within cylinders with shallow, approximately flat end caps: 5 µm long and 0.6 µm in diameter for *C. crescentus*, and 4 µm long and 0.6 µm in diameter for *E. coli* parameterized simulations. The spherical confinement model parameterized from the *C. crescentus* simulations had a diameter of 1.4 µm. Periodic simulation boxes had dimensions 3R × 3R × 1.2L for cylinders and 3R × 3R × 3R for spheres, where R and L denoted the confinement radius and cylinder length in simulation units, respectively.

#### Chromosome and RecA filament models

In the *C. crescentus* model (also in the spherical cell model), the intact chromosome comprised of 134,764 beads (154,666 in case of *E. coli* cell), with one bead representing approximately 30 bp of DNA (10 nm). Therefore each chromosome in *C. crescentus* cell corresponds approximately to 4.04 Mb of dsDNA, and 4.6 Mb in case of *E. coli*. In all of the models, adjacent DNA beads were connected by harmonic bonds, *U_b_(r) = k_b_(r −r_0_)²/2*, with r_0_ = 1 and k_b_ = 1000. DNA had no explicit bending potential, representing effective flexibility arising from chromosomal bending and structural heterogeneity associated with nucleoid proteins (*60*). DNA-DNA strand passage was permitted, thus, the model did not conserve DNA topology.

In the C. crescentus model the RecA filament comprised of 100 beads with equilibrium spacing of 1 unit and an effective steric size of 2 units, representing a filament of approximately 1 μm unless otherwise stated (*18*). Overlapping filament beads were used to suppress filament-DNA crossing while retaining DNA-DNA strand passage (Fig. S6B). Filament bonds used the same parameters as DNA. Filament bending was described by *U_θ_(θ) = k_θ_(θ − π)²/2*, with k_θ_ =100 in the baseline model. Persistence length was calibrated by fitting tangent correlations to *⟨t̂(0)·t̂(s)⟩ ∝ exp(−s/L_p_)*, yielding L_p_ ≈ 1 μm for k_θ_ = 100 (Fig. S6C,D).

The filament had a fixed contour polarity, with ends designated tip and tail; positive translocation was defined toward the tip. The damaged chromosome contained fewer DNA beads than the intact chromosome, reduced by the number of filament beads. In the Pendant configuration, the DNA formed a directly closed ring with one bead bonded to the filament tail. In the Bridge configuration, the DNA ring was opened and its two ends were bonded to opposite filament ends (Fig. 3E). All attachment bonds used the same harmonic parameters as DNA bonds. These geometries represented simplified chromosome-filament junctions rather than explicit molecular structures of the resected DSB.

#### Steric interactions and confinement

Nonbonded steric repulsion was described by the conservative DPD potential, *U_DPD_(r) = A(r_c_ − r)²/(2r_c_) for r < r_c_*, and zero otherwise. The repulsion amplitude was A = 10, with cutoff r_c_ = 2 for filament-DNA pairs and 1 for all other pairs. RecN beads had no nonbonded steric repulsion (A = 0 for all pairs involving RecN), and directly bonded neighbors were excluded from nonbonded interactions. Cylindrical confinement was imposed by intersecting a cylindrical wall of radius R with a concentric spherical wall of radius *√[(L/2)² + R²]*, producing shallow, approximately flat end caps. Wall interactions used the HOOMD-blue Gaussian potential with ε = 1, σ = 1, cutoff 2, and extrapolation distance 0.7, in simulation units.

#### RecN motor model

Unless otherwise stated, 20 RecN beads were distributed uniformly at random, fixed positions along the filament by harmonic bonds with equilibrium length 3 and stiffness 1000. Extended and bent conformations were imposed through harmonic RecN-RecA-RecA angle potentials with stiffness 5 and equilibrium angles 5π/8 and 3π/8, respectively, corresponding to orientations ±22.5° from the local filament normal (Fig. S6F). The displacement between these states was approximately 2.35 units (23.5 nm). All motors shared a common polarity, with the extended state facing the tip and the bent state facing the tail (Fig. S6G); this was a model assumption rather than an explicit biochemical description of RecN attachment. Motors followed the cycle extended/unbound → extended/bound → bent/bound → bent/unbound → extended/unbound (Fig. 2A). Every 100 timesteps, each motor was independently selected for updating with probability 0.2 (therefore selecting approximately 20% of the total motors). An extended, unbound motor bound the nearest DNA bead within 1.5 units (15 nm), excluding filament and RecN beads; failed binding attempts left its state unchanged. Either chromosome could be bound, and multiple motors could bind the same DNA bead. Motor-DNA binding activated a harmonic bond with equilibrium length 1 and stiffness 100; release set its stiffness to zero. Subsequent selected updates switched the motor to the bent conformation, released DNA, and restored the extended conformation. Without binding-related delays, the nominal mean cycle duration was 4 × 100/0.2 = 2000 timesteps, equivalent to 23.5 cycles s^-1^ under the cylindrical *C. crescentus* calibration. Update parameters were chosen by comparison with experimental filament speeds and traversal lengths (Fig. S6N–R).

#### Filament-DNA interactions and donor recognition

Weak nonspecific filament-DNA attraction represented transient chromosomal contacts and reduced filament localization at the confinement boundary. Donor recognition used stronger attraction between prescribed filament-donor pairs. Both interactions supplemented steric repulsion and used the potential *U(r) = −E_att_[1 − ((r − rm)/Δ)²]² for r_rep_ ≤ r ≤ r_att_*, and zero otherwise, where *rm = (r_rep_ + r_att_)/2* and *Δ = (r_att_ − r_rep_)/2*. Nonspecific attraction used E_att_ = 0.3, r_rep_ = 1.025, and r_att_ = 2.5, implemented as a tabulated pair potential with 1000 points. Donor-specific attraction used Eatt = 10, r_rep_ = 0.1, and r_att_ = 2, implemented as tabulated bond interactions with 100,000 points over distances of 0 –1000 simulation units; the potential and force were zero beyond r_att_.

Donor pairing followed a repeating, non-overlapping 3:2 mapping to represent the approximately 1.5-fold extension of RecA-bound ssDNA relative to dsDNA (Fig. S8A). Within each group, the first filament bead interacted with the first donor bead, the middle filament bead with both donor beads, and the third filament bead with the second donor bead. Any terminal group of one or two filament beads interacted with one donor bead. Thus, a 100-bead filament interacted with 67 donor beads, representing approximately 2 kb of dsDNA. Recognition was restricted to the homologous region corresponding to one side of the DSB. Both attractions were activated after filament assembly. Donor capture was defined as the first approach of any mapped pair within 2 units (20 nm), with donor-specific attraction stabilizing the captured complex.

#### Initialization and simulation protocol

Chromosomes were initialized independently as random walks in opposite cell halves, or opposite hemispheres for spherical cells. Systems were equilibrated before filament assembly for more than 3.4 million timesteps in both cylindrical and spherical *C. crescentus* and 5.4 million timesteps in *E. coli*. The filament was assembled from a pre-existing bead chain by sequentially assigning filament bending-angle and particle types from tip to tail. Angles were converted at regular intervals set by the prescribed assembly duration divided by the number of filament angles. Assembly lasted approximately 2.7 million timesteps in *C. crescentus* geometries and 3.8 million timesteps in *E. coli*. Except in shrinking-expanding simulations, filament length remained fixed after assembly, and motor cycling and nonspecific and donor-specific attractions were activated; motors were initially extended and unbound. Simulation time and the search clock were measured from the start of filament assembly. Runs comprised 60 million timesteps for cylindrical and spherical *C. crescentus* models and 100 million timesteps for *E. coli* (200 million for RecA filament without RecN-driven motion), including assembly but excluding prior equilibration. Translocation analyses used post-assembly trajectories.

#### Filament assembly-disassembly (shrinking-expanding) cycles

In this simulation variant, RecN motors were absent, and filaments underwent repeated assembly from tip to tail and complete disassembly from tail to tip. The sequential-update procedure assigned filament particle and bending-angle types during assembly and restored the original DNA types during disassembly, without adding or removing beads. Assembly and disassembly proceeded at equal rates, with an approximately 1 min equilibration interval between successive phases. Cycles continued until the end of the simulation.

#### Centrally fixed filament

In this simulation variant, a 4 µm filament, matching the cell length, was aligned along the longitudinal centerline. All filament beads were held fixed, and RecN motors were absent. DNA attachment and donor-recognition interactions were unchanged from the corresponding standard simulations.

#### Increased-friction simulations

The friction coefficient was increased from 1 to 10 for all particles. Time was recalibrated using the DNA-MSD procedure described below, yielding 4.7 × 10^5^ timesteps s^-1^. The motor-update interval was increased from 100 to 1000 timesteps, and filament assembly was performed over 10 million timesteps.

#### Time calibration

Simulation time was mapped to physical time by matching DNA-bead mean-square displacements (MSDs) to published chromosomal-locus measurements (*45*), with one length unit corresponding to 10 nm. Calibration used beads selected by the index slice 20000:100000 of the undamaged chromosome. Simulated MSDs were fitted with a fixed exponent of 0.4, and the fitted time interval over which MSD increased from 0.01 to 0.1 µm^2^ was equated to approximately 400 s. The same experimental reference and fitting procedure were used for all geometries, yielding approximately 4.7 × 10^4^ timesteps s^-1^ for cylindrical *C. crescentus*, 5.3 × 10^4^ for *E. coli*, and 3.9 × 10^4^ for spherical *C. crescentus* (Fig. S6A, S11A, and S13A).

#### Filament motion and donor encounter

Filament position was defined as the mean axial coordinate of its beads. Signed velocity was calculated from consecutive frames saved every 200,000 timesteps, and speed was its absolute value. Speed and traversal-length analyses were restricted to intervals for which the filament centroid remained within the central region, excluding 0.5 µm at either pole. Filament orientation was defined by the sign of the axial tip-tail separation. Traversal segments ended when this sign changed or the centroid left the central region, traversal length was the absolute net centroid displacement over each segment.

For complete cell traversals in simulations (Fig. 2D), traversal times were measured from the axial centroid trajectory after Gaussian smoothing with a standard deviation of one saved frame. Maxima at axial positions of 1.8 to 3.0 µm and minima at −3.0 to −1.8 µm, relative to the cell center, were identified with a minimum prominence of 0.1 µm. Consecutive extrema of the same type were grouped, and traversal time was measured from the last extremum in one group to the first extremum in the next, opposite-type group.

Search time was measured from the start of filament assembly to the first approach of any correctly mapped filament-donor pair within 20 nm. Search efficiency was the fraction of independent trajectories with such a contact within 20 min of assembly onset.

#### Mean-square displacement and DNA axial span

Three-dimensional MSDs were calculated as *MSD(τ) = ⟨|r(t + τ) − r(t)|²⟩* from unwrapped coordinates and averaged over the selected beads: indices 20000:100000 of the undamaged chromosome for DNA, and all filament beads for the filament. Values at equal lag times were averaged over available time origins within each trajectory, followed by averaging across independent simulations. The axial span of a 10-kb DNA segment (approximately 333 beads) immediately adjacent to the filament attachment was calculated in each frame as the maximum minus minimum axial bead coordinate.

#### Force measurements

Stall force was estimated using a DNA-detached filament by applying a constant load to its terminal tail bead along the cell axis after assembly. Loads of 0, 1, 2, 2.5, 3, and 3.5 simulation force units were applied in the direction opposing forward translocation. Mean axial tail velocity was calculated from frame-to-frame displacements over the final 100 frames of 10 trajectories per condition. A linear fit to the first three force-velocity points was extrapolated to zero velocity to estimate stall force.

Independently, the effective force transmitted through the filament-DNA attachment was estimated by varying the stiffness of the single bond connecting the filament tail to the closed DNA ring (k = 0.3, 1, and 3). The mean absolute deviation of its length from the equilibrium value of 1 was fitted against 1/k using linear regression with a freely fitted intercept. The slope estimated the effective force transmitted through this attachment, which coupled the filament to both directions of the DNA ring. Forces were converted using 0.41 pN per simulation force unit.

#### Spatial distributions and statistics

Longitudinal and radial filament distributions were calculated from bead axial positions and distances from the cylinder axis, respectively, pooling observations across all saved frames and trajectories. Radial positions were grouped into 10 equal-width bins spanning 0-0.3 µm, with each observation weighted by the inverse of its radial distance to account for cylindrical geometry. Weighted bin values were normalized to their maximum within each condition and displayed as concentric annuli representing relative density. Sample sizes, averaging procedures, and definitions of error bars are specified in the corresponding figure legends.

#### Implementation and analysis software

Filament assembly and RecN switching were implemented using HOOMD Custom Actions. Custom Python routines implemented donor-recognition interactions and trajectory analysis; post-processing used NumPy, SciPy and Matplotlib. Snapshots and videos were generated with VMD and/or Matplotlib.

#### Conservation analysis and phylogenetic tree

To determine the taxonomic distribution of RecA and RecN, we first compiled a set of orthologous sequences for each protein family, using the *Escherichia coli* proteins (UniProt: P0A7G6 and P05824, respectively) as queries in BLAST searches (BLAST+ v2.8.1 (*61*)) against the UniProt reference proteomes (*62*) and the NCBI non-redundant protein database (nr; (*63*)), with an E-value threshold of 1e-3. Bacterial sequences covering a broad taxonomic range were aligned with MAFFT (L-INS-i mode, v7.525; (*64*)) and visualized in Jalview (v2; (*65*)). Protein domains were annotated with HMMER (v3.4; (*66*)) against the Pfam database (v38.2; (*67*)). Selected reference sequences from these alignments were then used as BLAST queries against the UniProt reference proteomes (release 2026_02), with a stringent E-value threshold of 1e-10. Taxonomic lineages of the hits were retrieved from the NCBI Taxonomy database (*68*) based on their NCBI taxonomy identifiers (taxIDs).

The phylogenetic species tree was constructed following a previously described approach (*69*). Briefly, the tree was constructed using 16S rRNA sequences. One sequence per genome was extracted from NCBI. The sequences were aligned using MAFFT(*64*) with default options, followed by alignment trimming using BMGE v1.12. Using IQTREE v1.6.5(*70*), a maximum likelihood-based phylogeny was built with the best model chosen using ModelFinder (–m MF option) against ∼900 other models. Branch supports were assessed using 1,000 ultrafast bootstrap approximations (-bb 1,000 –bnni option). The final tree for visualization was pruned to contain 10 major phyla. Online tool iTOL(*71*) was used for visualization and RecA and RecN presence/absence was overlaid on the phylogenetic tree.

### Analytical models

#### Estimation of force exerted on the filament by trailing DNA

Let *z* denote the projection of the end-to-end vector of the labelled chromosomal segment onto the long axis of the cell. In the absence of a DSB the segment is at equilibrium, so ⟨z⟩₀ = 0 and *z* fluctuates with variance ⟨z²⟩₀. Under a weak applied force the segment responds as an entropic spring of stiffness k_BT/⟨z²⟩₀, so that

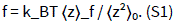

However, the experimentally measured quantity is the longitudinal span *S* of the MipZ localisation, not the end-to-end distance. For a relaxed Gaussian chain,

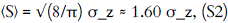

σ_z being the standard deviation of the axial end-to-end displacement, since ⟨S⟩ is the expected range of a one-dimensional Brownian path with endpoint variance σ_z². The undamaged span S₀ ≈ 0.2 µm therefore gives σ_z ≈ 125 nm and ⟨z²⟩₀ ≈ 1.6 × 10⁴ nm². Following DSB induction the span increases to S ≈ 0.8 µm, which, for an extended state, is approximately equal to ⟨z⟩_f:

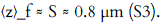

Substituting (S2) and (S3) into (S1) with k_BT = 4.1 pN·nm gives f ≈ 0.2 pN of tension force. Furthermore, in the pendant conformation, both resected DNA ends are tethered at the filament tail, together producing f ≈ 0.4 pN.

This is a lower bound estimate due to two systematic effects. First, the span of the compact undamaged localization (which resides in the denominator) is close to the diffraction limit and is likely to be overestimated. Second, in steady towing, the tension at contour position *s* is the accumulated drag of the chain downstream of it, so tension decreases with distance from the filament and the value measured at 30 kb is a lower bound on the load experienced by the filament.

#### Analytical model of homology search by cell traversing filaments

Our polymer simulations demonstrate that RecN-driven translocation enables efficient homology search; however, their computational nature may obscure the minimal principles defining the chance and rate of target discovery. We therefore developed a minimal analytical model that reduces homology search to a first-passage encounter between a translocating recognition filament and a diffusing target locus. The model provides an intuitive description of the search process and predicts how target-encounter kinetics are controlled by the geometry and dynamics of the searching filament, the fluctuating target locus, and the cellular environment.

In this model, the RecA filament is represented as a rigid rod moving parallel to the long cell axis at a constant velocity V_filament_ along a randomly chosen straight trajectory (Fig. S10K). As the filament moves through the chromosome, it scans encountered loci for homology, recognizing the homologous target upon first collision.

The central premise of the model is that diffusion of the target sets its effective capture radius. As the filament passes a target monomer, the monomer undergoes compact Rouse diffusion and repeatedly explores a dense “cloud” of surrounding positions (*44*). When the filament passes through the “cloud” of any monomer, the monomer collides with and gets progressively tested by every segment of the filament, making capture nearly certain. Accordingly, the probability of target capture during a traversal is approximated by the probability that the filament intersects the union of the clouds explored by the target monomers. This probability can be estimated by projecting the cloud and filament trajectory on the 2D nucleoid cross-section. In this projection, the trajectory reduces to a single dot, randomly chosen on the nucleoid cross-section; if this dot overlaps the 2D projection of the cloud, the search is successful. Consequently, the probability of capture can be estimated as the area of a 2D projection of the target cloud divided by the cross sectional area of the nucleoid:

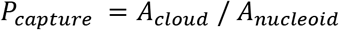

To estimate this probability, we first estimate the radius of the diffusive cloud R_cloud_. We approximate it as the extent of subdiffusive motion of the monomers of the target during the time interval in which filament monomers and target monomers pass by one another:

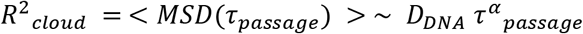

Where D_DNA_ is the generalized diffusion coefficient, α is the anomalous diffusion exponent and τ_passage_ is the passage time, defined self-consistently as:

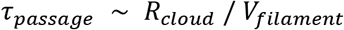

where V_filament_ is the velocity of the filament. Combining the two equations gives:

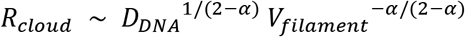

For Rouse chromosome dynamics with α=1/2, this becomes:

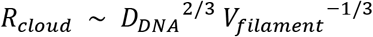

Using the calibration *MSD*(*t* = 400*s*) = 0.1 µ*m*^2^ adopted above for the chromosomal-locus dynamics (*45*), we obtain

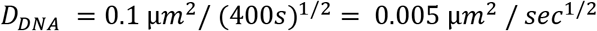

With the measured filament velocity

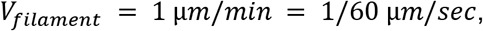

the self-consistent passage time and cloud radius are

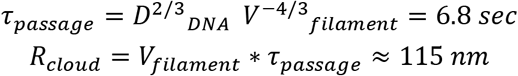

We model the conformation of the target as a 3D random walk broadened by diffusive motion into a “cloud” of thickness R_cloud_ – a mathematical object known as a 3D Wiener sausage (*72*). Its projection is a 2D Wiener sausage, whose area can be approximated using the short-time expansion:

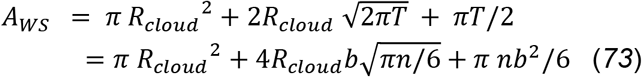

where n is the number of independent three-dimensional steps of length b that form the random walk, and T is the Brownian duration *T* = *R*_⊥_^2^ / 2 = *nb*^2^/3.

Assuming the traversal trajectory is positioned randomly and uniformly within a nucleoid of radius R_nuc_ = 300nm, the homology 2kb target composed of n = 66 steps of 30bp with length of b=10nm each gives

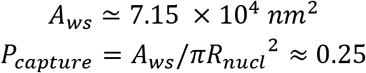

## Supplementary figure legends

**Figure S1: RecN dynamically associates with translocating RecA filament**.

**A)** Survival assay of single (RecN-YFP, RecA-mCh) and double tagged strains (RecN-YFP RecA-mCh) in comparison to wild type, deletion of RecA and deletion of RecN with and without DSB (10µM vanillate). Representative images from three independent repeats shown. **B)** Western blot showing RecN-YFP expression after 1.5h of DSB induced with 500 µM vanillate. RpoA was used as loading control. **C-D)** (left) Representative montage and kymograph of single tag RecN-YFP position normalized to cell length. (right) Intensity line profiles of each type of RecN localization. **E-F)** Representative montage and kymograph from dual tag imaging of RecA (magenta) and freely diffusing cytoplasmic YFP (yellow) position normalized to cell length. (Imaging interval – 5 seconds, scale bar-2µm) RecA filamentation is induced using 15µg/ml norfloxacin.

**Figure S2:RecN dynamically associates with translocating RecA filament**.

**A, C)** Representative montages and kymographs of dual tagged RecA-mCherry (upper) and RecN-YFP (lower) position normalized to cell length. (Imaging interval – 5 seconds, scale bar-2µm). **B, D)** Correlation plot of normalized intensities of RecA (X-axis) and RecN (Y-axis) accompanied with corresponding frequency distributions.

**Figure S3: RecN dynamically associates with translocating RecA filament**.

**A)** Cumulative frequency distribution of inter-position distance between RecN and RecA (grey) plotted against inter-position distance between RecN and a random pixel position in the cell (black) (n = 561 data points pooled from three independent repeats). **B)** Cumulative frequency distribution of inter-position distance between RecA and RecN (magenta) plotted against inter-position distance between RecA and a random pixel position in the cell (black) (n = 1114 datapoints pooled from three independent repeats). **C)** Probability density of fraction of area occupied by RecN localization on RecA filament (n = 150 datapoints pooled from three independent repeats). **D)** Probability density of circularity of RecN focus (purple) and extended (grey) localizations (n = at least 100 pooled from three independent repeats). **E)** Probability density of dwell time of each type of RecN localisation (n = 100 cells pooled from three independent repeats). **F)** Probability density of total dwell time per traversal for each type of RecN localisation (n = 100 cells pooled from three independent repeats).

**Figure S4: RecN dynamically associates with translocating RecA filament**.

**A)** Representative montages of dual tagged RecA-mCherry (upper) and RecN-YFP (lower) position normalized to cell length in WT background. (Imaging interval – 10 seconds, scale bar-2µm). **B)** Representative montages of dual tagged RecA-mCherry (upper) and RecNK35A-GFP (lower) position normalized to cell length in ATP binding deficient background of RecN (Imaging interval – 2 minutes, scale bar-2µm). **C)** Survival assay of dual tagged strain in WT and RecN ATP binding deficient background (RecNK35A) with and without DSB induced with 8 µM norfloxacin.

**Figure S5: RecN dynamically associates with translocating RecA filament**.

**A)** Photobleaching trace of total RecN-YFP in the cell tracked over 1500 frames (imaged without delay) for the cell shown in figure 1J. (inset) Zoomed in view of photobleaching trace over first 100 frames to show step-wise bleaching events of localization. **B)** Probability density of the number of RecN molecules in the cell (top x-axis) and RecN-YFP intensity in the cell in the first frame (bottom x-axis) (n = 150 traces from three individual repeats) **C)** Probability density of single RecN-YFP step sizes (n = 150 datapoints from three individual repeats) **D)**(top) Kymograph of cytoplasmic YFP showing one-step bleaching of YFP intensity within 10 seconds. (bottom) Photobleaching trace of YFP (imaged without delay). **E)** Probability density of photobleaching step sizes (n = 278 traces from three independent repeats). **F-H)** (top) Representative montages and RecN intensity normalized to total cell intensity across time. Coloured bars represent the type of RecN localization. (Montage in panel F repeated from figure 1D).

**Fig S6: RecN motors produce efficient RecA filament translocations**

**A)** Mean-squared displacement (MSD) of a subset of DNA monomers in the baseline simulations, averaged over time origins and simulation trajectories (n = 20). Simulation time was calibrated by matching the lag-time interval over which the MSD increased from 0.01 to 0.1 µm^2^ to the corresponding experimental interval of approximately 400 s, using a power-law exponent of 0.4 (*45*), resulting in time conversion of 1 s = ∼47000 timesteps. The bottom and top axes show lag time in simulation steps and calibrated seconds, respectively. **B)** Schematic of the coarse grained RecA filament in the model, each monomer has a pairwise exclusion radius of 1 unit when interacting with other RecA monomers and 2 units when interacting with the DNA monomers. **C)** Decay of the tangent-tangent correlation function, ⟨cos⁡θ⟩, with separation along the chain (in monomer units) for different harmonic angle stiffnesses K, expressed in simulation energy units per radian squared. Increasing K slows the decay of orientational correlations, indicating greater chain stiffness. **D)** Persistence length extracted from the correlation decay as a function of K. The persistence length increases approximately linearly with harmonic angle force constant, as indicated by the dashed gray linear fit line. **E)** Schematic of the gradual filament building process. **F)** Schematic of the RecA associated RecN particle, the RecA-RecN bond length is 3 units (30 nm), and the distance travelled by the RecN monomer during the conformation change in the simulation model is 2.35 units (23.5 nm). **G)** Illustration of RecN conformations polarity with respect to the polarity of the RecA filament. The positive end represents the tip of the filament and the negative end represents the tail. **H)** MSD curves for RecA filament with and without RecN (blue and orange curves, respectively), and DNA (grey), with corresponding slopes as dashed lines for reference (pooled across 20 simulation trajectories for each). Shaded regions indicate the standard deviation across all observations. **I)** Distribution of frame-to-frame longitudinal speeds of the RecA filament centroid, pooled across 20 simulation trajectories. Speeds were calculated as the absolute change in centroid position along the cell’s long axis divided by the elapsed time, using a 200-frame segment beginning at frame 30 of each trajectory. The dashed line represents the median speed of the filament. **J)** Distribution of frame-to-frame longitudinal speeds of the RecA filament centroid, pooled across 20 simulation trajectories each for different numbers of RecN units on the RecA filament. Speeds were calculated as the absolute change in centroid position along the cell’s long axis divided by the elapsed time, using a 200-frame segment beginning at frame 30 of each trajectory. **K)** Distribution of traversal length of the RecA filament for different numbers of RecN units on the RecA filament (n = 20 trajectories each), while keeping other parameters as constant, traversal length is measured as the displacement along the long axis of the cell made by the filament centroid before reversing its direction along the long axis of the cell. **L)** MSD curves of RecA filament for different numbers of RecN units on the RecA filament along with DNA for comparison, highlighting slopes of the curves as thin dashed lines. **M)** Distribution of frame-to-frame longitudinal speeds of the RecA filament centroid, pooled across 20 simulation trajectories each for different RecA filament lengths. **N)** Number of RecN cycles per second, based on the combination of update frequency and update steps, for details see Materials and methods. **O)** Distribution of filament speed (µm/min) based on the combination of update frequency and update steps (pooled across 20 simulation trajectories for each combination). **P)** Median filament speed (µm/min) based on the combination of update frequency (probability of a successful conformational update attempt) and update steps (the interval between motor-update attempts), RecN update steps – 100, 200, 500, 1000, and RecN update frequency – 0.1, 0.2, 0.5 (for exact calculations see Materials and methods). The default combination is highlighted with black boundary. **Q)** Distribution of filament traversal length (µm) based on the combination of update frequency and update steps (pooled across 20 simulation trajectories for each combination). **R)** Median filament traversal length (µm) based on the combination of update frequency and update steps.

**Fig S7: RecN-dependent RecA filament translocation and mean-squared displacement in simulations**.

**A)** Three example trajectories for *C. crescentus* simulations with RecN assisted RecA filament traversals, successive displayed snapshots are separated by approximately 38 s. **B)** Three example trajectories for *C. crescentus* simulations without RecN, successive displayed snapshots are separated by approximately 38 s.

**Fig S8: RecN induced RecA filament translocations enable efficient homology search**

**A)** RecA filament-donor short range attraction scheme, where interactions follow a repeating, non-overlapping 3:2 pattern, with each group of three RecA monomers interacting with a corresponding group of two donor monomers. **B)** Three example trajectories for *C. crescentus* simulations with RecN assisted RecA filament traversals leading to successful donor capture, successive displayed snapshots are separated by approximately 38 s. **C)** Cumulative frequency of number of RecA filament traversals before successful donor capture for the 92 trajectories with successful donor capture out of 98 total trajectories. Simulations where search was not completed within the simulation time were excluded from this analysis. Zero traversals implies donor capture before the first completed pole-to-pole traversal. **D)** Three example trajectories for *C. crescentus* simulations without RecN, showing minimal filament diffusion and failure to capture donor DNA, successive displayed snapshots are separated by approximately 38 s.

**Fig S9: RecA filament stiffness and conformation govern the filament motion**

**A)** Example trajectories for *C. crescentus* simulations, with different persistence lengths (0.05, 0.1, 0.2, 0.25, 2 µm), successive displayed snapshots are separated by approximately 25 s. **B)** Distribution of longitudinal (z-axis) projected span of RecA filament (measured as the difference between the maximum and minimum monomer coordinates along the cell’s long axis) for different filament persistence lengths of 0.05, 0.1, 0.2, 0.25, 0.5, 1.0, 2.0 µm, (pooled across 20 simulation trajectories for each). **C)** Illustration of the effect of filament stiffness on motion: high stiffness aligns local motor forces, whereas greater flexibility reduces their alignment and weakens persistent directional motion. **D)** Representative simulated trajectory of RecA filament in Pendant (left) and Bridge (right) configurations, showing the motion of the two DNA flanks adjacent to the DSB (blue and yellow color), successive displayed snapshots are separated by approximately 25 s. **E)** Illustration showing the effect of different RecA filament-DNA conformations on its motion. **F)** Distribution of frame-to-frame longitudinal speeds of the RecA filament centroid, compared across 3 conditions: standard model, tenfold increased friction, DNA-detached filament, i.e. a free filament (pooled across 20 simulation trajectories for each). In case of tenfold increased friction, the simulation’s default friction coefficient was increased to 10 (γ = 10), and simulation time was recalibrated. **G)** Bond extension of the filament-DNA bond length relative to its equilibrium value of 1.0 simulation length unit, plotted against inverse harmonic bond stiffness, 1/K (pooled across 12 simulation trajectories for each condition). The dashed line shows a linear regression with a freely fitted intercept, its slope estimates the total force exerted by the RecN motors to drive filament motion, resulting in the force of ∼0.76pN. **H)** Force-velocity relationship measured using a DNA-detached filament to exclude the contribution of the attached DNA chain to the force estimate. Points show mean frame-to-frame longitudinal tail velocities pooled across 10 trajectories per force condition, using only the final 100 frames of each trajectory to exclude initial transients in filament and motor motion. Error bars indicate the standard deviation of the pooled frame-to-frame velocities. Stall force was estimated by extrapolating a linear fit to the first three force conditions to zero velocity (vertical dashed line, 1.18 pN). For panels B and F, measurements were restricted to configurations in which the filament centroid was at least 0.5 µm from either cell pole to minimize pole effects. Violin plots display the central 95% of observations (2.5th-97.5th percentiles), with tails omitted for visual clarity. White points indicate medians, and thick black bars indicate interquartile ranges. Summary statistics were calculated from all eligible observations before percentile trimming for display.

**Figure S10: Chromosomal interactions shape RecA filament translocation and nucleoid exploration**

**(A)** Schematic of a bacterial cell and its radial cross-section, illustrating two alternative filament distributions: peripheral (black) and central (within the cell interior, grey) localization, with their predicted projected density profiles shown below. The tick indicates the profile consistent with the experimental observations (panel B), whereas the cross indicates the inconsistent profile, supporting preferential filament localization within the cell interior rather than at the periphery. **B)** Heatmap of RecA filament intensity across the short axis of the cell normalized to cell width (n = 232 cells pooled from three independent repeats). **C)** Maximum intensity 3-dimensional projection of RecA-GFP (left) localization and along the XY and XZ axis. White dotted line indicates cell boundaries. **D)** Heatmap of RecA filament intensity across the XZ axis of the cell normalized to cell width (n = 12 cells pooled from three independent repeats). **E)** Representative montage and kymograph showing RecA-YFP position normalized to cell length imaged simultaneously in epifluorescence (top) and TIRF (bottom) (imaging interval – 2 seconds, scale bar-2 µm). **F)** Probability density of dwell time of RecA-YFP localization in epifluorescence (pink) and TIRF (grey). **G)** Schematic for the RecA-DNA nonspecific short range attraction. **H)** Radial distribution of filament positions, weighted by inverse radial distance to account for the increasing cross-sectional area at larger radii. Radial distance is measured from the cell’s longitudinal axis in presence (top) and absence (bottom) of the short range nonspecific filament-DNA attraction (pooled across 20 simulation trajectories for each condition). **I)** Filament coordinates aggregated over the simulation trajectory and classified by radial distance from the cell’s longitudinal axis: peripheral, >0.15 µm, and central, <0.15 µm. Top, with nonspecific filament-DNA attraction; bottom, without attraction. **J)** Cumulative fraction of simulation trajectories in which the RecA filament captured the donor, plotted against search time for the standard case (with filament-DNA attraction, orange, n = 98) and without filament-DNA attraction (blue, n = 100). The inset reports 20 min search efficiency for each. Dashed lines indicate the times at which 90% of searches were completed in each condition, labels 15 and 29 min denote the corresponding search times. **K)** Illustration of proposed theoretical model, each traversal of the RecA filament covers the longitudinal section of the cell, scanning the DNA for homology which undergoes diffusive motion within the chromosome and therefore provides multiple opportunities for the RecA filament and donor to pair.

**Fig S11: Passive cell-long RecA filaments do not support efficient homology search in *E. coli***

**A)** Mean-squared displacement (MSD) of a subset of DNA monomers in the *E. coli* parameterized simulations, averaged over time origins and simulation trajectories (n = 20). Simulation time was calibrated by matching the lag-time interval over which the MSD increased from 0.01 to 0.1 µm^2^ to the corresponding experimental interval of approximately 400 s, using a power-law exponent of 0.4 (*45*), resulting in time conversion of 1 s = ∼53000 timesteps. The bottom and top axes show lag time in simulation steps and calibrated seconds, respectively. **B)** Cumulative fraction of simulation trajectories in which the RecA filament captured the donor, plotted against search time for *E. coli* parameterized simulations (n = 96) with cell length long (4 µm) RecA filament, without RecN-driven motion. These simulations were more than 60 min long and the inset reports 20 min search efficiency. **C)** Example trajectory for the *E. coli* parameterized simulation with cell length long RecA filament (4 µm), without RecN-driven motion. Successive displayed snapshots are separated by approximately 56 s. **D)** Distribution of longitudinal (z-axis) projected span of RecA filament (measured as the difference between the maximum and minimum monomer coordinates along the cell’s long axis), plotted as the fraction of complete filament length of 4 µm (pooled across 96 simulation trajectories for *E. coli* parameterized simulations without RecN-driven motion). The dashed vertical line represents the median of the distribution. **E)** Example trajectory for the *E. coli* parameterized simulation with cell length long RecA filament with persistence length of 2 µm (compared to 1 µm in baseline model), without RecN-driven motion. Successive displayed snapshots are separated by approximately 56 s. **F)** Cumulative fraction of simulation trajectories in which the RecA filament captured the donor, plotted against search time for *E. coli* parameterized simulations (n = 99) with cell length long (4 µm) RecA filament with persistence length of 2 µm, without RecN-driven motion. The inset reports 20 min search efficiency. **G)** Distribution of longitudinal (z-axis) projected span of RecA filament with persistence length of 2 µm, plotted as the fraction of complete filament length of 4 µm (pooled across 99 simulation trajectories for *E. coli* parameterized simulations without RecN-driven motion). The dashed vertical line represents the median of the distribution. **H)** Example trajectory for the *E. coli* parameterized simulation with actively shrinking-expanding cell length long filament (maximum length = 4 µm), without RecN-driven motion. Successive displayed snapshots are separated by approximately 56 s. **I)** Cumulative fraction of simulation trajectories in which the RecA filament captured the donor, plotted against search time for *E. coli* parameterized simulations (n = 98) with actively shrinking-expanding cell length long RecA filament (maximum length = 4 µm), without RecN-driven motion. The inset reports 20 min search efficiency. **J)** Distribution of longitudinal (z-axis) projected span of actively shrinking-expanding RecA filament, plotted as the fraction of complete filament length of 4 µm (pooled across 98 simulation trajectories for *E. coli* parameterized simulations without RecN-driven motion). The dashed vertical line represents the median of the distribution. **K)** Representative simulation snapshot showing the artificially stretched cell length long RecA filament, fixed at the cell center along the longitudinal cell axis. **L)** Cumulative fraction of simulation trajectories in which the RecA filament captured the donor, plotted against search time for *E. coli* parameterized simulations (n = 100) with artificially stretched cell length long RecA filament and fixed at the cell center along the longitudinal cell axis. The inset reports 20 min search efficiency.

**Figure S12: RecA and RecN are conserved across diverse bacterial phyla**

**A)** Heatmap showing percentage of organisms with both RecA and RecN, only RecA, only RecN and neither RecA and RecN across 38 diverse bacterial phyla. Number of representative species in each phyla is shown against the phyla name.

**Figure S13: Homology search without RecN-driven motion is inefficient in spherical cells**

**A)** Mean-squared displacement (MSD) of a subset of DNA monomers in the spherical confinement (diameter = 1.4 µm) model parameterized from the *C. crescentus* simulations, averaged over time origins and simulation trajectories (n = 19). Simulation time was calibrated by matching the lag-time interval over which the MSD increased from 0.01 to 0.1 µm^2^ to the corresponding experimental interval of approximately 400 s, using a power-law exponent of 0.4 (*45*), resulting in time conversion of 1 s = ∼39000 timesteps. The bottom and top axes show lag time in simulation steps and calibrated seconds, respectively. **B)** Representative simulated trajectory for a spherical confinement (diameter = 1.4 µm) model parameterized from the *C. crescentus* simulations, showing a 1 μm long RecA filament without RecN-driven motion, with persistence length of 1 µm. Successive displayed snapshots are separated by approximately 1.1 min. **C)** Cumulative fraction of simulation trajectories in which the RecA filament captured the donor, plotted against search time, highlighting homology search efficiency, for spherical *C. crescentus* cells without RecN-driven motion, for 3 different fixed filament lengths of 1, 2, and 4 µm, and persistence length of 1 µm (n = 20 each). The inset reports 20 min search efficiency. **D)** Representative simulated trajectory for a spherical confinement (diameter = 1.4 µm) model parameterized from the *C. crescentus* simulations, showing actively shrinking and expanding RecA filament (maximum length = 1 μm) without RecN-driven motion, with persistence length of 1 µm. Successive displayed snapshots are separated by approximately 1.1 min. **E)** Cumulative fraction of simulation trajectories in which the RecA filament captured the donor, plotted against search time, highlighting homology search efficiency, for spherical *C. crescentus* cells with actively shrinking and expanding RecA filament, for 3 different maximum filament lengths of 1, 2, and 4 µm, and persistence length of 1 µm (n = 14, 24, 24, respectively). The inset reports 20 min search efficiency.

## Supplementary tables

Table S1: RecA-RecN conservation across diverse bacterial phyla.

Table S2: Bacterial strains used in the study

Table S3: Plasmids used in the study

Table S4: Oligonucleotides used in the study

## Acknowledgments

We thank the members of the Goloborodko and Badrinarayanan labs for their productive discussions. We thank Jakub Wiktor and Johan Elf for helpful feedback on the manuscript, and Beer Chakra Sen and Johan Elf for sharing reagents. The computational results presented were obtained using the CLIP cluster and Austrian Scientific Computing (ASC) infrastructure. We have used AI-based services Grammarly (versions 1.128 to v.1.165), Claude (versions Opus 4.6-5.5, Fable 5.1), and ChatGPT (versions GPT Sol 5.5-6.1) for manuscript editing.

## Funding

Austrian Academy of Sciences (AGo, AGu); Austrian Science Fund (FWF) grant SFB F 8804-B “Meiosis” (AGo, AGu); European Research Council (ERC), European Union’s Horizon 2020 research and innovation programme grant agreement no. 101163751 (AGo); Tata Institute of Fundamental Research (IA, AB); Anusandhan National Research Foundation grant ANRF/ ARG/ 2025/ 001742/ LS (AB); Department of Atomic Energy, Government of India, Project Identification number RTI 4006 (AB).

## Competing interests

Authors declare that they have no competing interests.

## Data and materials availability

All data mentioned in this work is shown in the Figures. All raw data and material are available upon request to corresponding authors.

## Supplementary Materials

Figs. S1 to S13

Tables S1 to S4

## Notes

### Competing Interest Statement

The authors have declared no competing interest.

