## Supplemental Figures 1-13 for "Active transport of RecA filaments enables genome-wide homology search"

### Figure S1

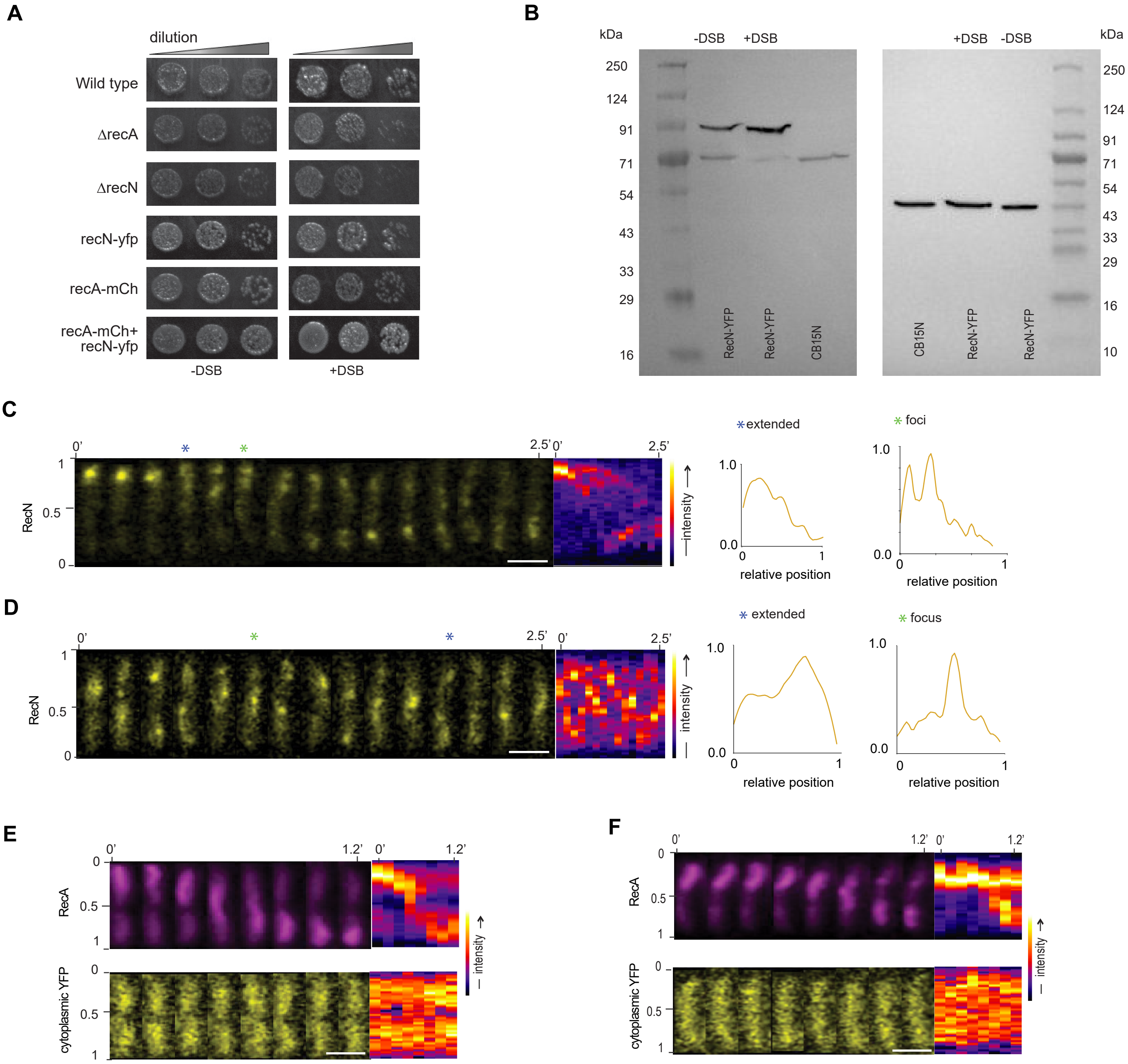


A
dilution
Wild type
ΔrecA
ΔrecN
recN-yfp
recA-mCh
recA-mCh+ recN-yfp
-DSB
+DSB
B
kDa
-DSB
+DSB
250
124
91
71
54
43
33
29
16
RecN-YFP
RecN-YFP
CB15N
+DSB
-DSB
kDa
250
124
91
71
54
43
33
29
16
10
CB15N
RecN-YFP
RecN-YFP
C
0’
*
*
2.5’
0’
2.5’
1
0.5
0
RecN
intensity
* extended
1.0
0.0
0
1
relative position
* foci
1.0
0.0
0
1
relative position
D
0’
*
*
2.5’
0’
2.5’
1
0.5
0
RecN
intensity
* extended
1.0
0.0
0
1
relative position
* focus
1.0
0.0
0
1
relative position
E
0’
1.2’
0’
1.2’
0
0.5
1
RecA
0
0.5
1
cytoplasmic YFP
intensity
F
0’
1.2’
0’
1.2’
0
0.5
1
RecA
0
0.5
1
cytoplasmic YFP
intensity

### Figure S2

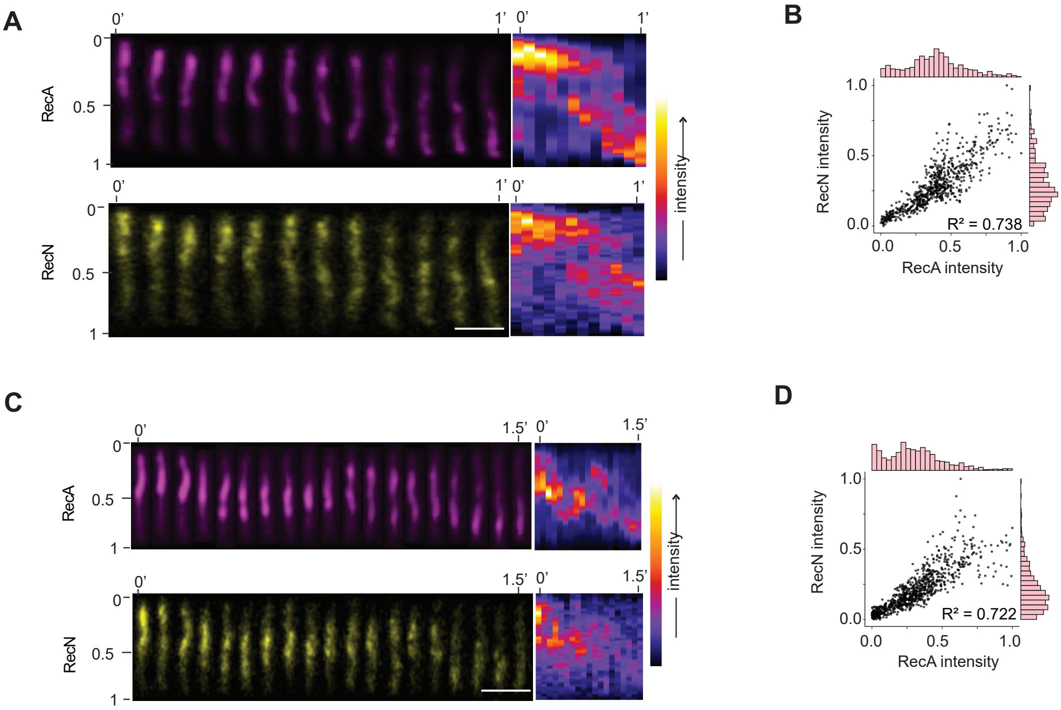

A
RecA
0'
1'
0'
1'
0
0.5
1
RecN
0'
1'
0'
1'
0
0.5
1
intensity
B
RecN intensity
1.0
0.5
0.0
0.0
0.5
1.0
RecA intensity
$R^2 = 0.738$
C
RecA
0'
1.5'
0'
1.5'
0
0.5
1
RecN
0'
1.5'
0'
1.5'
0
0.5
1
intensity
D
RecN intensity
1.0
0.5
0.0
0.0
0.5
1.0
RecA intensity
$R^2 = 0.722$

### Figure S3

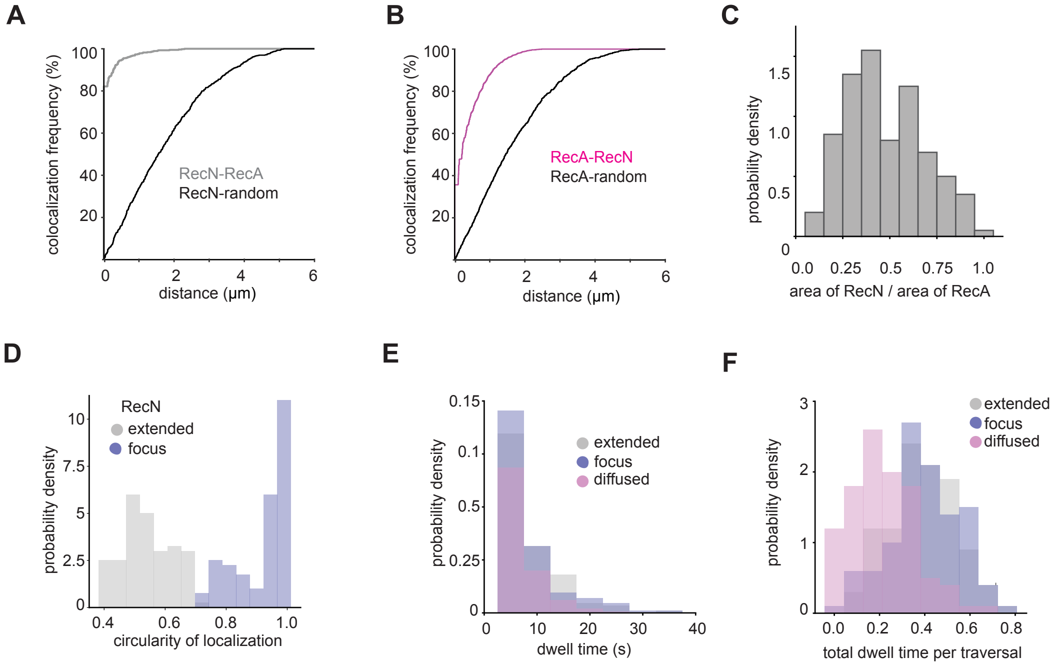

A
colocalization frequency (%)
100
80
60
40
20
RecN-RecA
RecN-random
0 2 4 6
distance (µm)
B
colocalization frequency (%)
100
80
60
40
20
RecA-RecN
RecA-random
0 2 4 6
distance (µm)
C
probability density
1.5
1.0
0.5
0
0.0 0.25 0.5 0.75 1.0
area of RecN / area of RecA
D
probability density
10
7.5
5
2.5
0
RecN
extended
focus
0.4 0.6 0.8 1.0
circularity of localization
E
probability density
0.15
0.1
0.5
0.25
0
extended
focus
diffused
0 10 20 30 40
dwell time (s)
F
probability density
3
2
1
0
extended
focus
diffused
0.0 0.2 0.4 0.6 0.8
total dwell time per traversal

### Figure S4

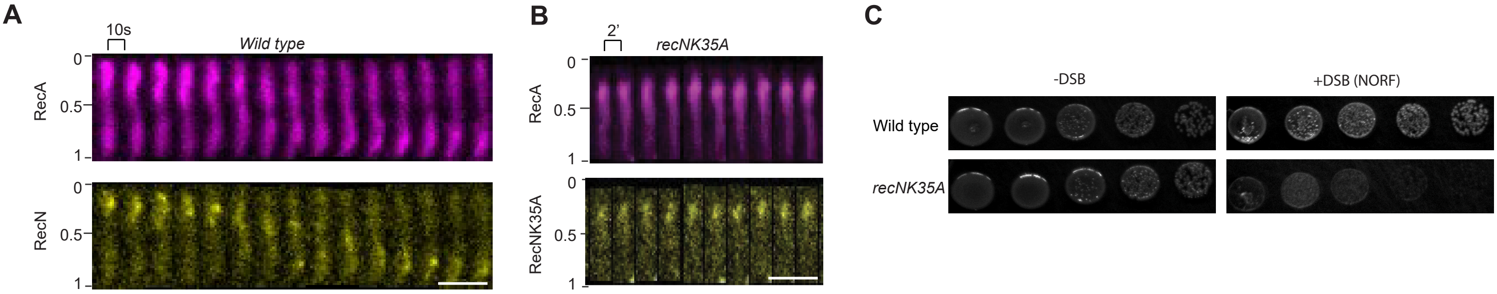


A
10s
*Wild type*
RecA
0
0.5
1
RecN
0
0.5
1
B
2’
*recNK35A*
RecA
0
0.5
1
RecNK35A
0
0.5
1
C
-DSB
+DSB (NORF)
Wild type
*recNK35A*

### Figure S5

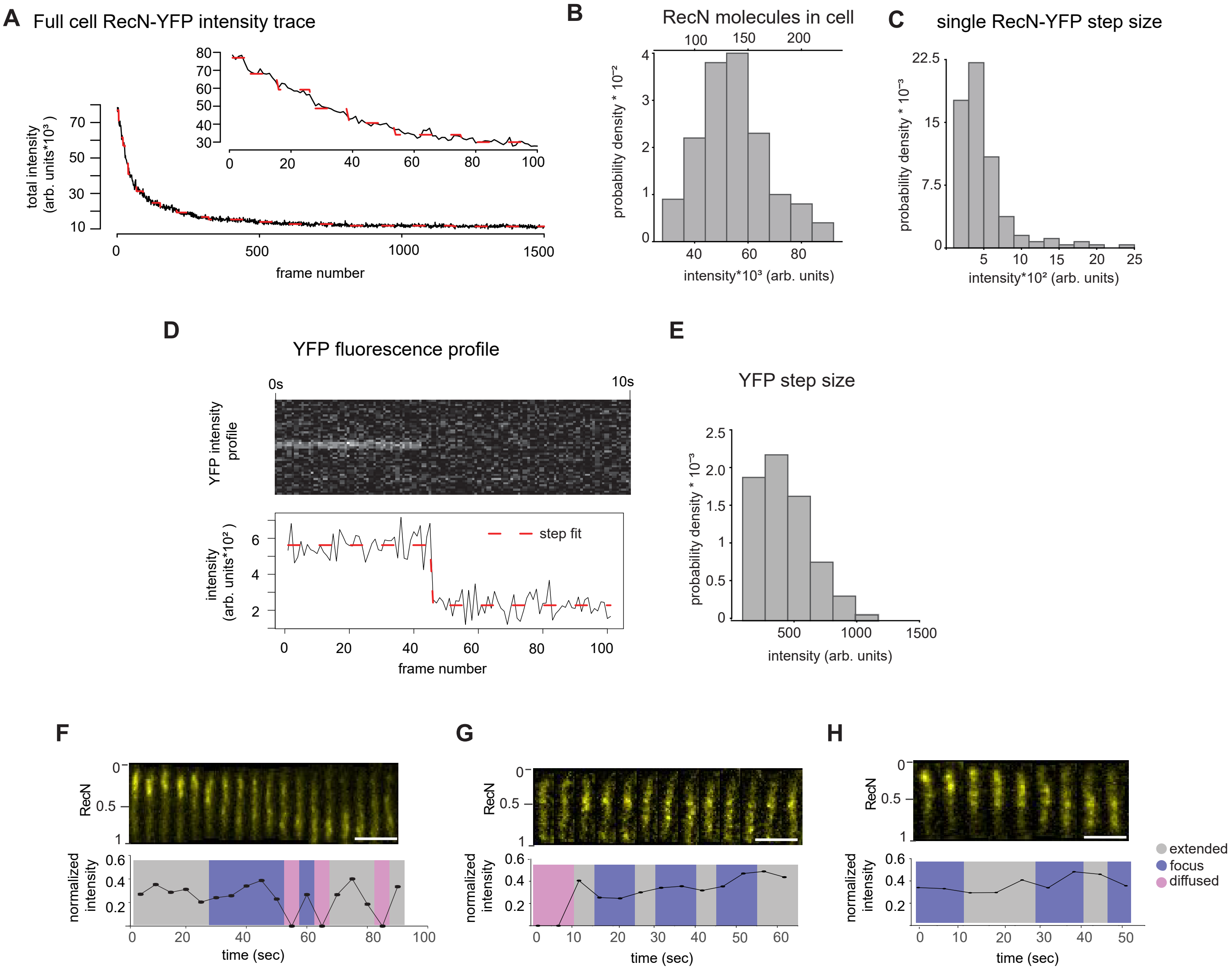


A
Full cell RecN-YFP intensity trace
total intensity (arb. units*$10^3$)
70
50
30
10
0 500 1000 1500
frame number
80
70
60
50
40
30
0 20 40 60 80 100
B
RecN molecules in cell
100 150 200
probability density * $10^{-2}$
4
3
2
1
0
40 60 80
intensity*$10^3$ (arb. units)
C
single RecN-YFP step size
probability density * $10^{-3}$
22.5
15
7.5
0
5 10 15 20 25
intensity*$10^2$ (arb. units)
D
YFP fluorescence profile
0s 10s
YFP intensity profile
intensity (arb. units*$10^2$)
6
4
2
step fit
0 20 40 60 80 100
frame number
E
YFP step size
probability density * $10^{-3}$
2.5
2.0
1.5
1
0.5
0
500 1000 1500
intensity (arb. units)
F
RecN
0
0.5
1
normalized intensity
0.6
0.4
0.2
0 20 40 60 80 100
time (sec)
G
RecN
0
0.5
1
normalized intensity
0.6
0.4
0.2
0 10 20 30 40 50 60
time (sec)
H
RecN
0
0.5
1
normalized intensity
0.6
0.4
0.2
0 10 20 30 40 50
time (sec)
extended
focus
diffused

### Figure S6

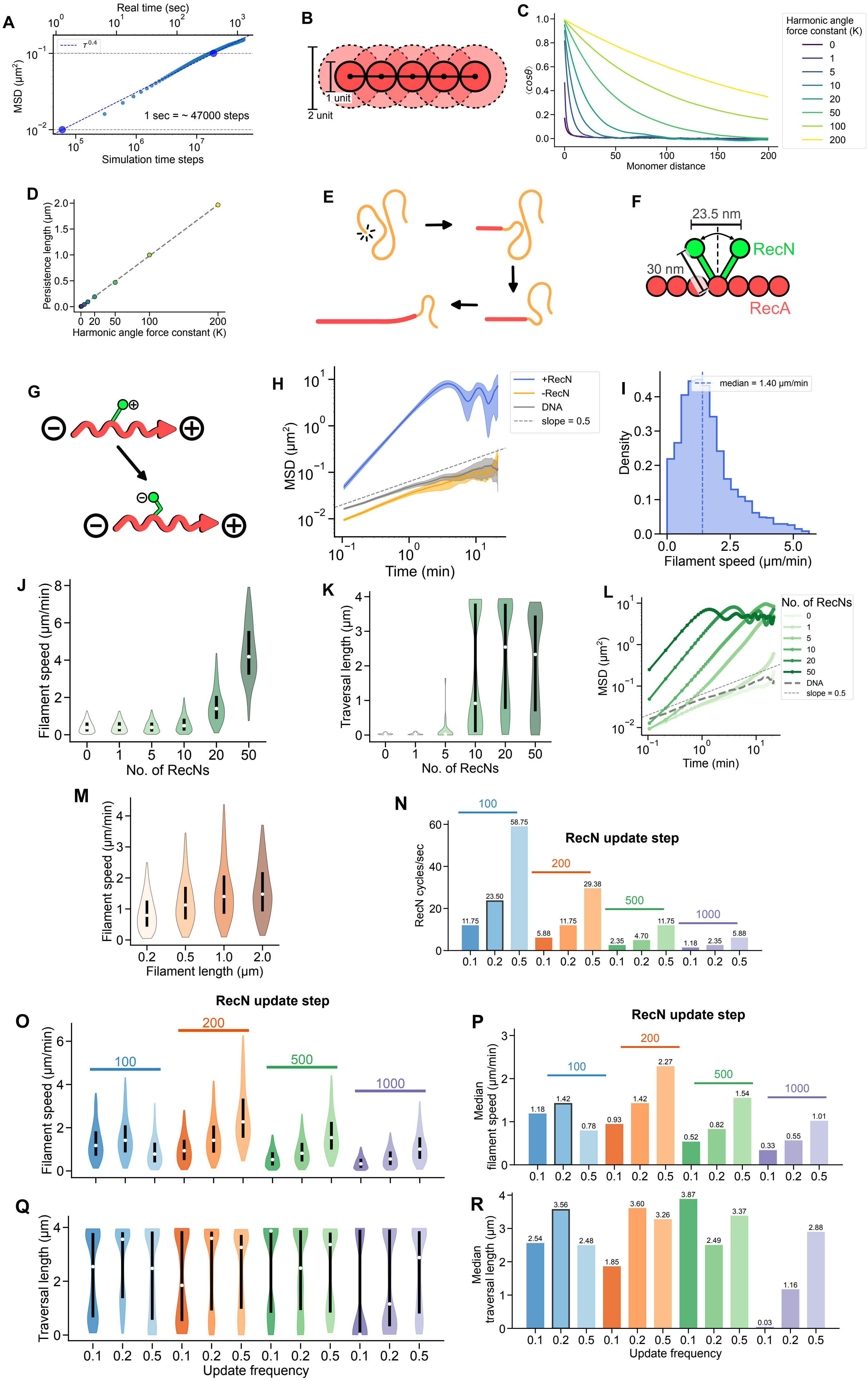

A
Real time (sec)
$10^0$ $10^1$ $10^2$ $10^3$
$\tau^{0.4}$
MSD (μm$^2$)
$10^{-1}$ $10^{-2}$
1 sec = ~ 47000 steps
$10^5$ $10^6$ $10^7$
Simulation time steps
B
1 unit
2 unit
C
$\langle cos\theta \rangle$
1.0 0.8 0.6 0.4 0.2 0.0
0 50 100 150 200
Monomer distance
Harmonic angle force constant (K)
0
1
5
10
20
50
100
200
D
Persistence length (μm)
2.0 1.5 1.0 0.5 0.0
0 20 50 100 200
Harmonic angle force constant (K)
E
F
23.5 nm
30 nm
RecN
RecA
G
− + +
− − +
H
MSD (μm$^2$)
$10^1$ $10^0$ $10^{-1}$ $10^{-2}$
$10^{-1}$ $10^0$ $10^1$
Time (min)
+RecN
-RecN
DNA
slope = 0.5
I
median = 1.40 μm/min
Density
0.4 0.3 0.2 0.1 0.0
0.0 2.5 5.0
Filament speed (μm/min)
J
Filament speed (μm/min)
8 6 4 2 0
0 1 5 10 20 50
No. of RecNs
K
Traversal length (μm)
4 3 2 1 0
0 1 5 10 20 50
No. of RecNs
L
MSD (μm$^2$)
$10^1$ $10^0$ $10^{-1}$ $10^{-2}$
$10^{-1}$ $10^0$ $10^1$
Time (min)
No. of RecNs
0
1
5
10
20
50
DNA
slope = 0.5
M
Filament speed (μm/min)
4 3 2 1 0
0.2 0.5 1.0 2.0
Filament length (μm)
N
RecN update step
100 200 500 1000
RecN cycles/sec
60 40 20 0
11.75 23.50 58.75 5.88 11.75 29.38 2.35 4.70 11.75 1.18 2.35 5.88
0.1 0.2 0.5 0.1 0.2 0.5 0.1 0.2 0.5 0.1 0.2 0.5
O
RecN update step
100 200 500 1000
Filament speed (μm/min)
6 4 2 0
P
RecN update step
100 200 500 1000
Median filament speed (μm/min)
3 2 1 0
1.18 1.42 0.78 0.93 1.42 2.27 0.52 0.82 1.54 0.33 0.55 1.01
0.1 0.2 0.5 0.1 0.2 0.5 0.1 0.2 0.5 0.1 0.2 0.5
Q
Traversal length (μm)
4 2 0
0.1 0.2 0.5 0.1 0.2 0.5 0.1 0.2 0.5 0.1 0.2 0.5
Update frequency
R
Median traversal length (μm)
4 3 2 1 0
2.54 3.56 2.48 1.85 3.60 3.26 3.87 2.49 3.37 0.03 1.16 2.88
0.1 0.2 0.5 0.1 0.2 0.5 0.1 0.2 0.5 0.1 0.2 0.5
Update frequency

### Figure S7

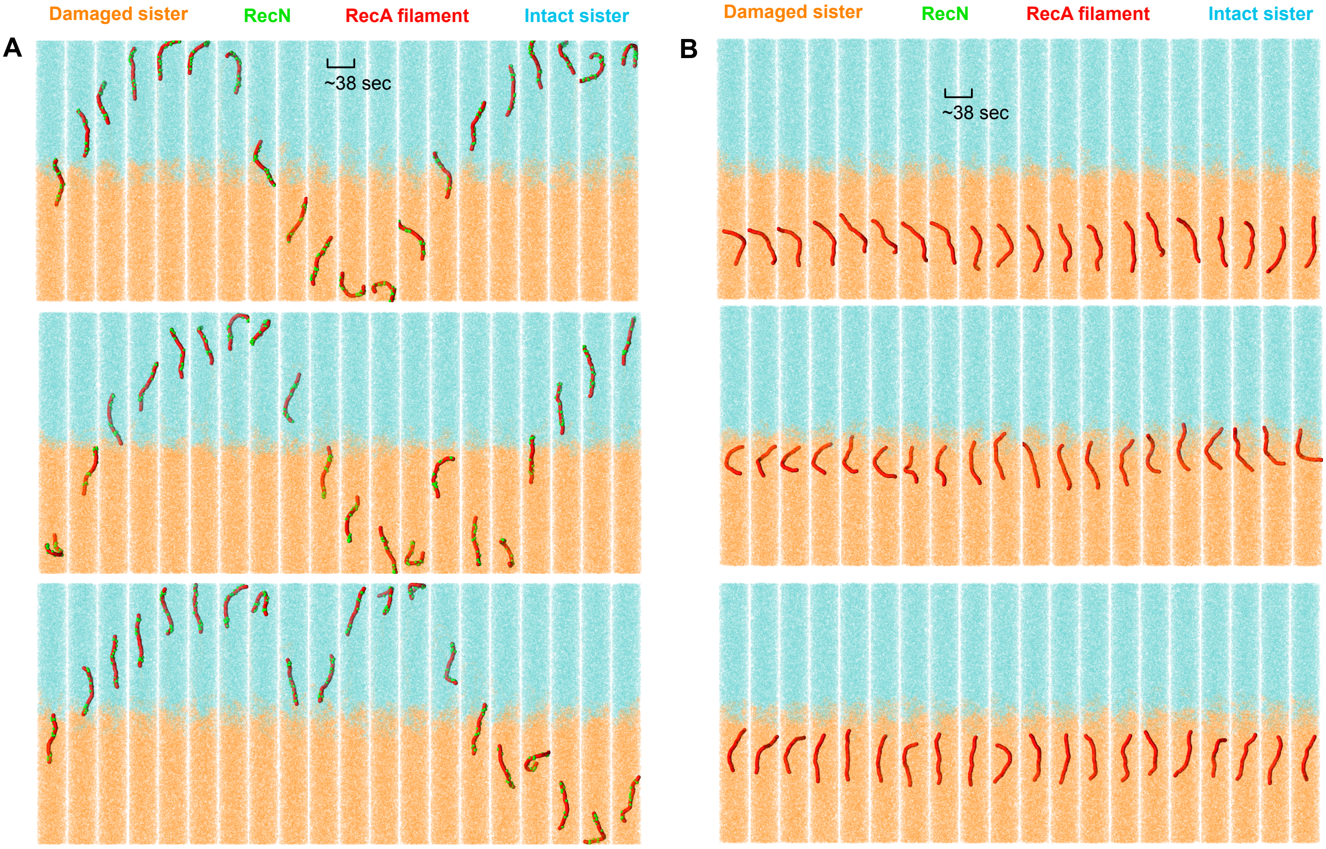


A
Damaged sister
RecN
RecA filament
Intact sister
~38 sec
B
Damaged sister
RecN
RecA filament
Intact sister
~38 sec

### Figure S8

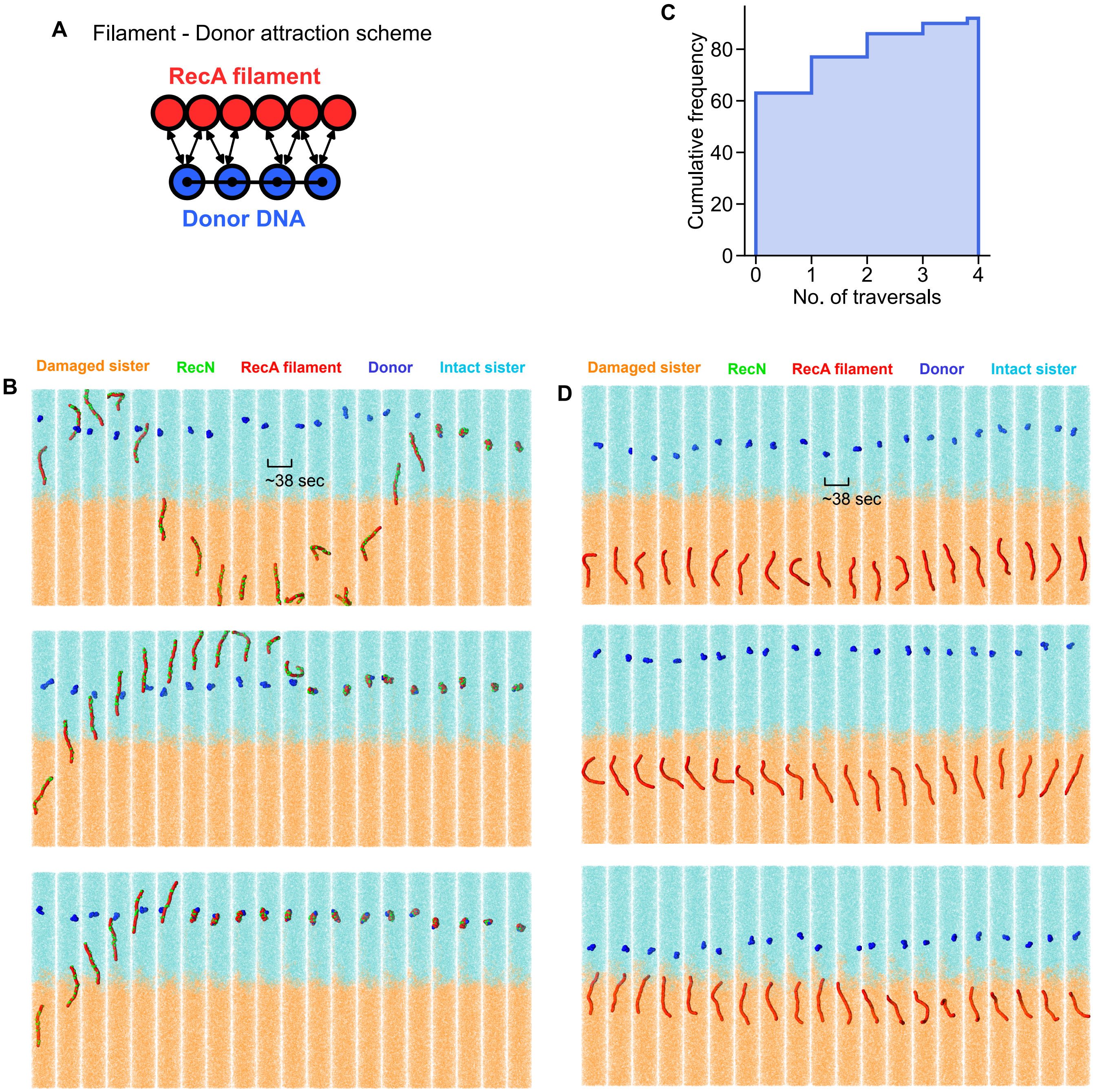

A
Filament - Donor attraction scheme
RecA filament
Donor DNA
C
Cumulative frequency
0
20
40
60
80
0
1
2
3
4
No. of traversals
B
Damaged sister
RecN
RecA filament
Donor
Intact sister
~38 sec
D
Damaged sister
RecN
RecA filament
Donor
Intact sister
~38 sec

### Figure S9

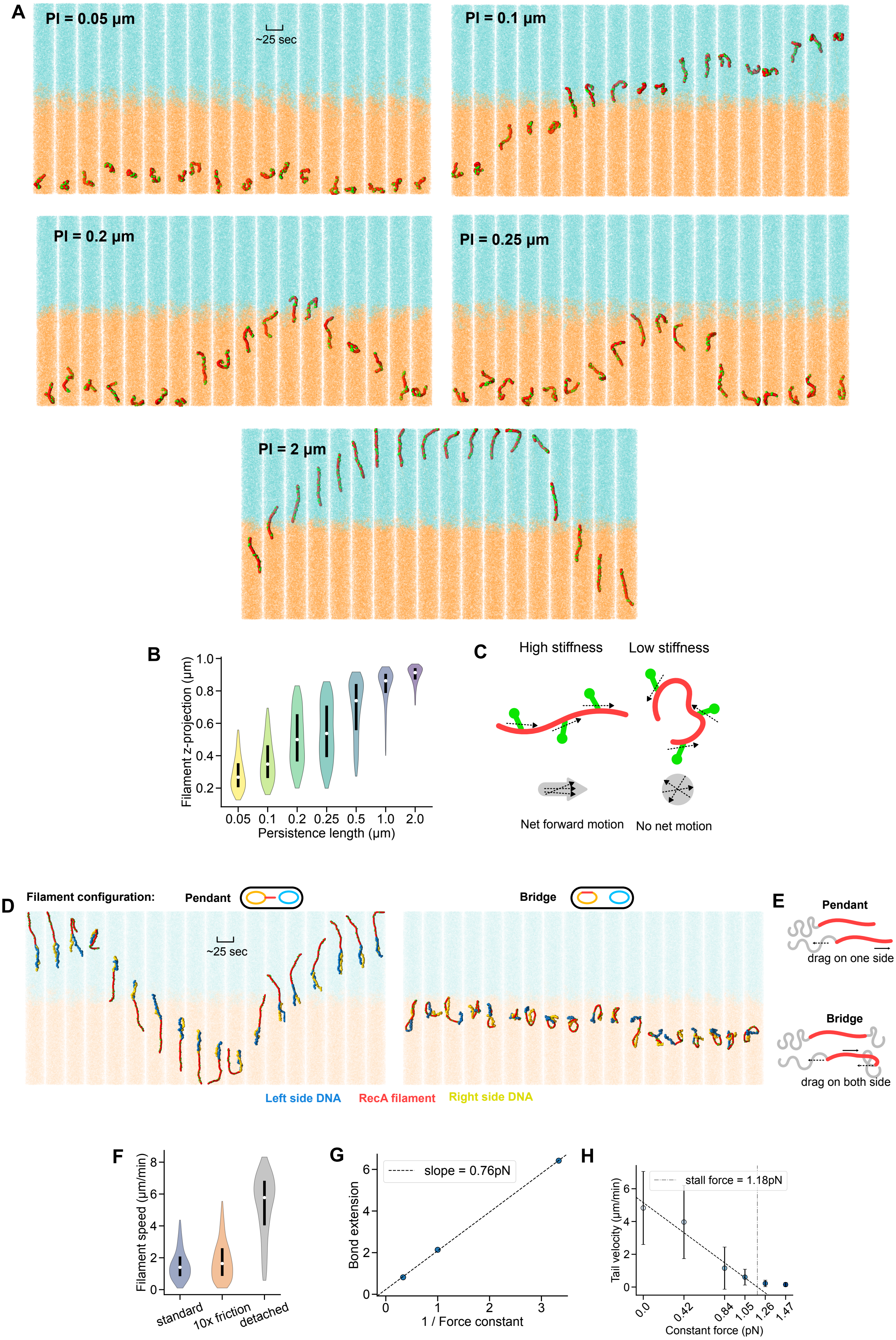

A
Pl = 0.05 µm
~25 sec
Pl = 0.1 µm
Pl = 0.2 µm
Pl = 0.25 µm
Pl = 2 µm
B
Filament z-projection (µm)
1.0
0.8
0.6
0.4
0.2
0.05 0.1 0.2 0.25 0.5 1.0 2.0
Persistence length (µm)
C
High stiffness
Low stiffness
Net forward motion
No net motion
D
Filament configuration:
Pendant
Bridge
~25 sec
Left side DNA
RecA filament
Right side DNA
E
Pendant
drag on one side
Bridge
drag on both side
F
Filament speed (µm/min)
8
6
4
2
0
standard
10x friction
detached
G
Bond extension
6
4
2
0
slope = 0.76pN
0 1 2 3
1 / Force constant
H
Tail velocity (µm/min)
6
4
2
0
stall force = 1.18pN
0.0 0.42 0.84 1.05 1.26 1.47
Constant force (pN)

### Figure S10

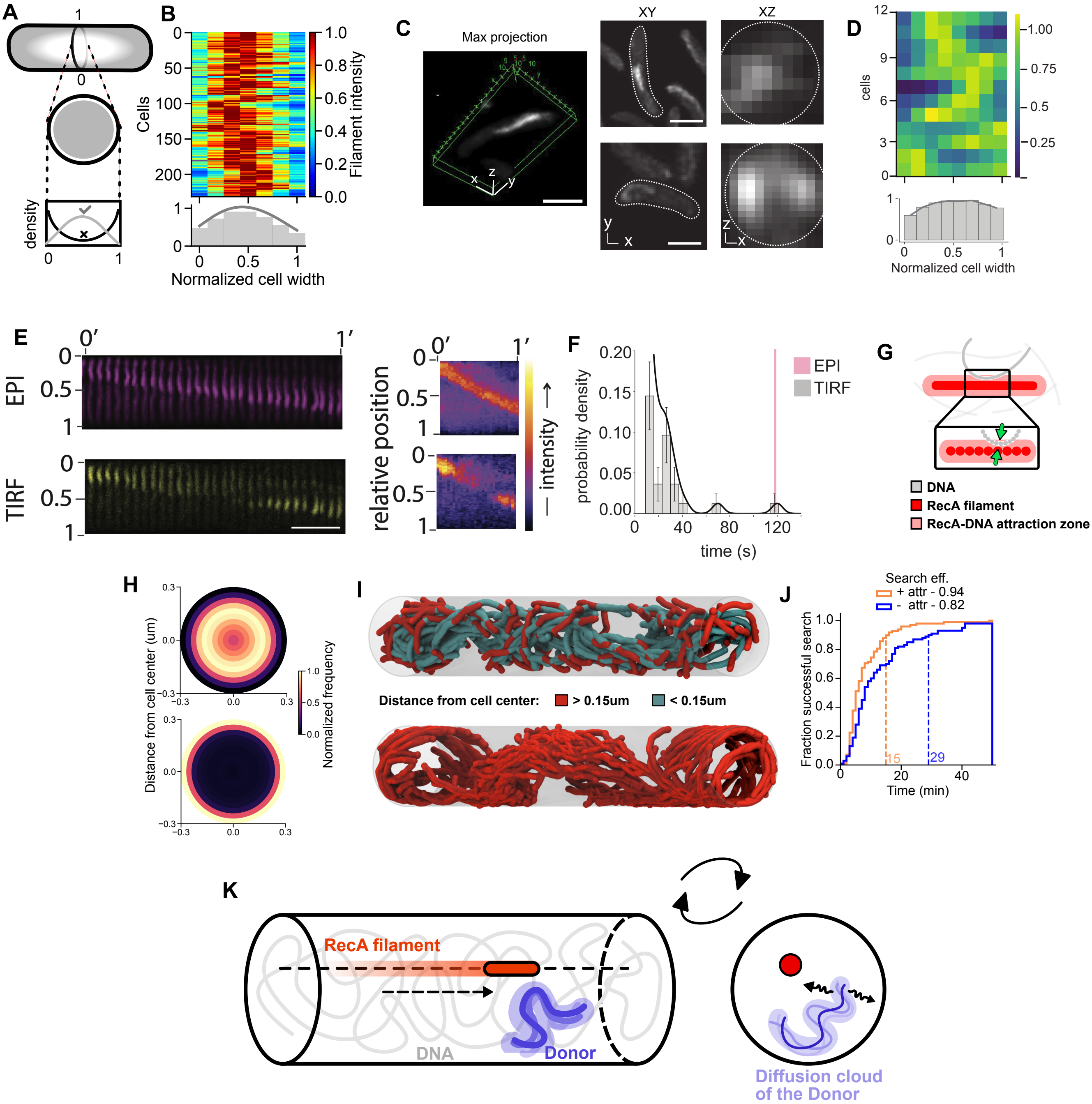


A
1
0
density
0 1
B
Cells
0
50
100
150
200
1.0
0.8
0.6
0.4
0.2
0.0
Filament intensity
1
0
0 0.5 1
Normalized cell width
C
Max projection
x
z
y
XY
XZ
y
x
z
x
D
cells
12
9
6
3
0
1.00
0.75
0.5
0.25
1
0
0 0.5 1
Normalized cell width
E
0′ 1′
EPI
0
0.5
1
TIRF
0
0.5
1
0′ 1′
relative position
0
0.5
1
0
0.5
1
— intensity →
F
probability density
0.20
0.15
0.10
0.05
0.00
0 40 80 120
time (s)
EPI
TIRF
G
DNA
RecA filament
RecA-DNA attraction zone
H
Distance from cell center (um)
0.3
0.0
−0.3
−0.3 0.0 0.3
0.3
0.0
−0.3
−0.3 0.0 0.3
1.0
0.5
0.0
Normalized frequency
I
Distance from cell center:
> 0.15um
< 0.15um
J
Search eff.
+ attr - 0.94
- attr - 0.82
Fraction successful search
1.0
0.8
0.6
0.4
0.2
0.0
15
29
0 20 40
Time (min)
K
RecA filament
DNA
Donor
Diffusion cloud of the Donor

### Figure S11

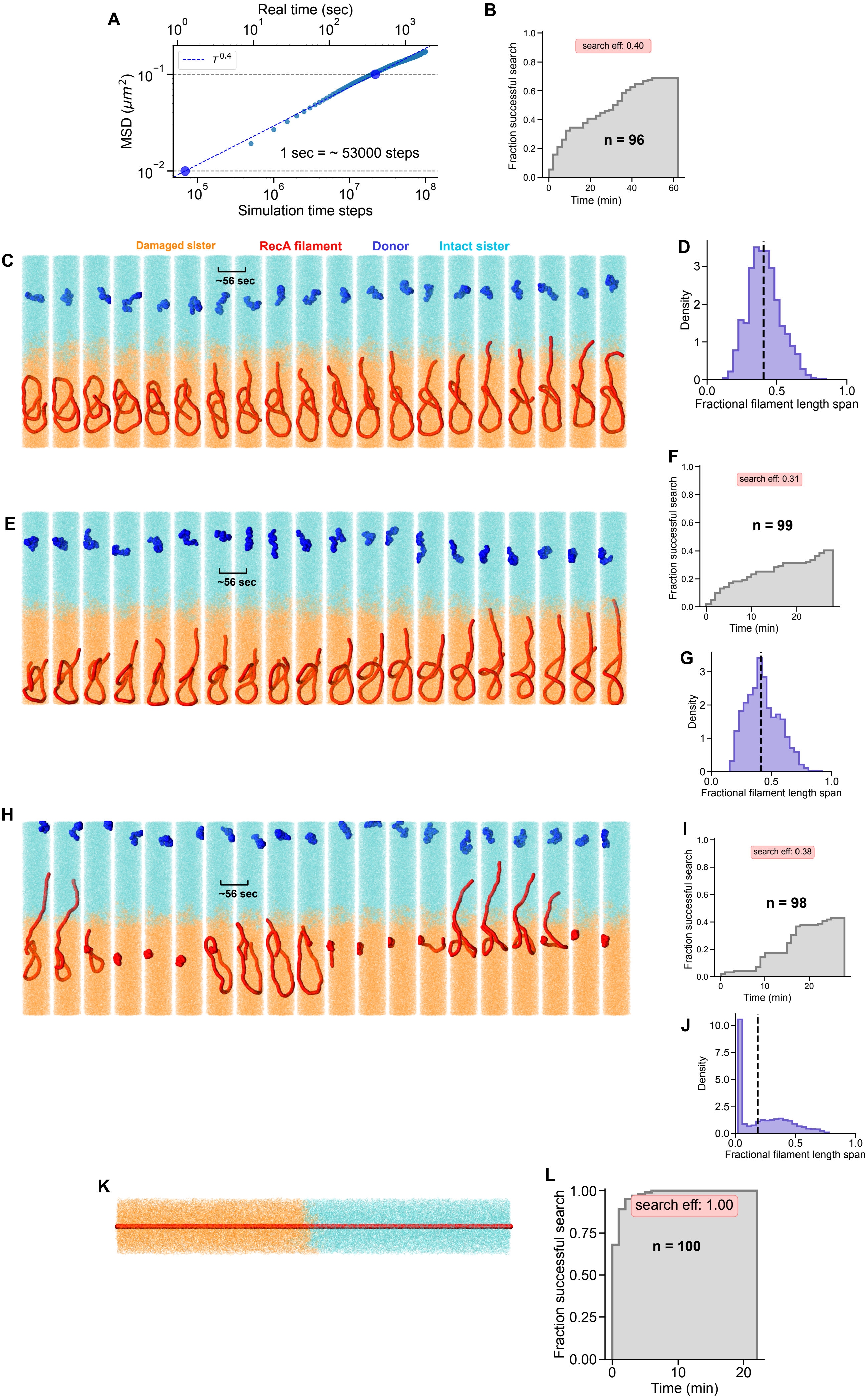


A
Real time (sec)
$10^0$ $10^1$ $10^2$ $10^3$
$\tau^{0.4}$
MSD ($\mu m^2$)
$10^{-1}$
$10^{-2}$
1 sec = ~ 53000 steps
$10^5$ $10^6$ $10^7$ $10^8$
Simulation time steps
B
search eff: 0.40
n = 96
Fraction successful search
0.0 0.2 0.4 0.6 0.8 1.0
0 20 40 60
Time (min)
C
Damaged sister
RecA filament
Donor
Intact sister
~56 sec
D
Density
0 1 2 3
0.0 0.5 1.0
Fractional filament length span
E
~56 sec
F
search eff: 0.31
n = 99
Fraction successful search
0.0 0.2 0.4 0.6 0.8 1.0
0 10 20
Time (min)
G
Density
0 1 2 3
0.0 0.5 1.0
Fractional filament length span
H
~56 sec
I
search eff: 0.38
n = 98
Fraction successful search
0.0 0.2 0.4 0.6 0.8 1.0
0 10 20
Time (min)
J
Density
0.0 2.5 5.0 7.5 10.0
0.0 0.5 1.0
Fractional filament length span
K
L
search eff: 1.00
n = 100
Fraction successful search
0.00 0.25 0.50 0.75 1.00
0 10 20
Time (min)

### Figure S12

**A**

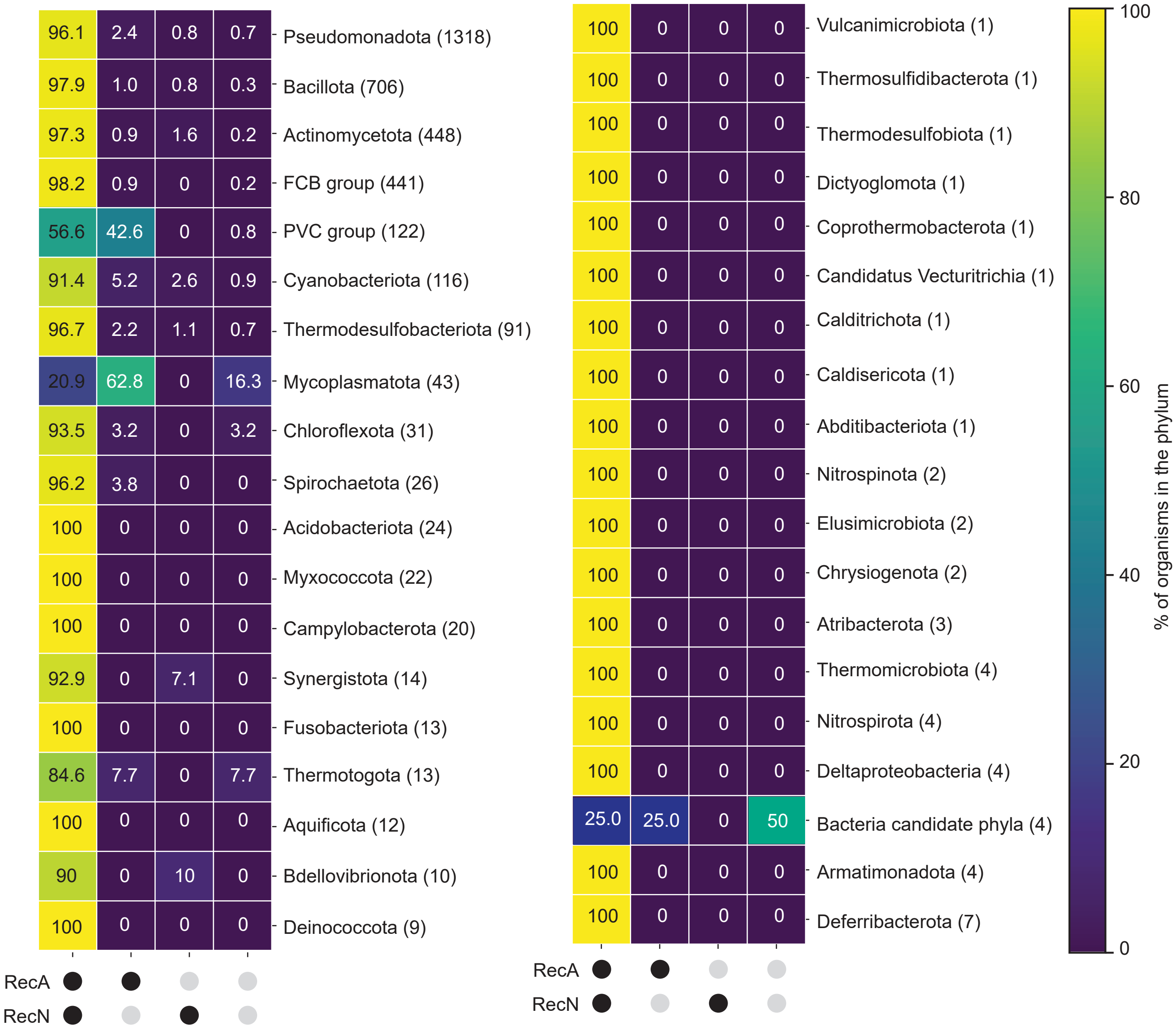

96.1 2.4 0.8 0.7 Pseudomonadota (1318)
97.9 1.0 0.8 0.3 Bacillota (706)
97.3 0.9 1.6 0.2 Actinomycetota (448)
98.2 0.9 0 0.2 FCB group (441)
56.6 42.6 0 0.8 PVC group (122)
91.4 5.2 2.6 0.9 Cyanobacteriota (116)
96.7 2.2 1.1 0.7 Thermodesulfobacteriota (91)
20.9 62.8 0 16.3 Mycoplasmatota (43)
93.5 3.2 0 3.2 Chloroflexota (31)
96.2 3.8 0 0 Spirochaetota (26)
100 0 0 0 Acidobacteriota (24)
100 0 0 0 Myxococcota (22)
100 0 0 0 Campylobacterota (20)
92.9 0 7.1 0 Synergistota (14)
100 0 0 0 Fusobacteriota (13)
84.6 7.7 0 7.7 Thermotogota (13)
100 0 0 0 Aquificota (12)
90 0 10 0 Bdellovibrionota (10)
100 0 0 0 Deinococcota (9)
RecA
RecN
100 0 0 0 Vulcanimicrobiota (1)
100 0 0 0 Thermosulfidibacterota (1)
100 0 0 0 Thermodesulfobiota (1)
100 0 0 0 Dictyoglomota (1)
100 0 0 0 Coprothermobacterota (1)
100 0 0 0 Candidatus Vecturitrichia (1)
100 0 0 0 Calditrichota (1)
100 0 0 0 Caldisericota (1)
100 0 0 0 Abditibacteriota (1)
100 0 0 0 Nitrospinota (2)
100 0 0 0 Elusimicrobiota (2)
100 0 0 0 Chrysiogenota (2)
100 0 0 0 Atribacterota (3)
100 0 0 0 Thermomicrobiota (4)
100 0 0 0 Nitrospirota (4)
100 0 0 0 Deltaproteobacteria (4)
25.0 25.0 0 50 Bacteria candidate phyla (4)
100 0 0 0 Armatimonadota (4)
100 0 0 0 Deferribacterota (7)
RecA
RecN
100
80
60
40
20
0
% of organisms in the phylum

### Figure S13

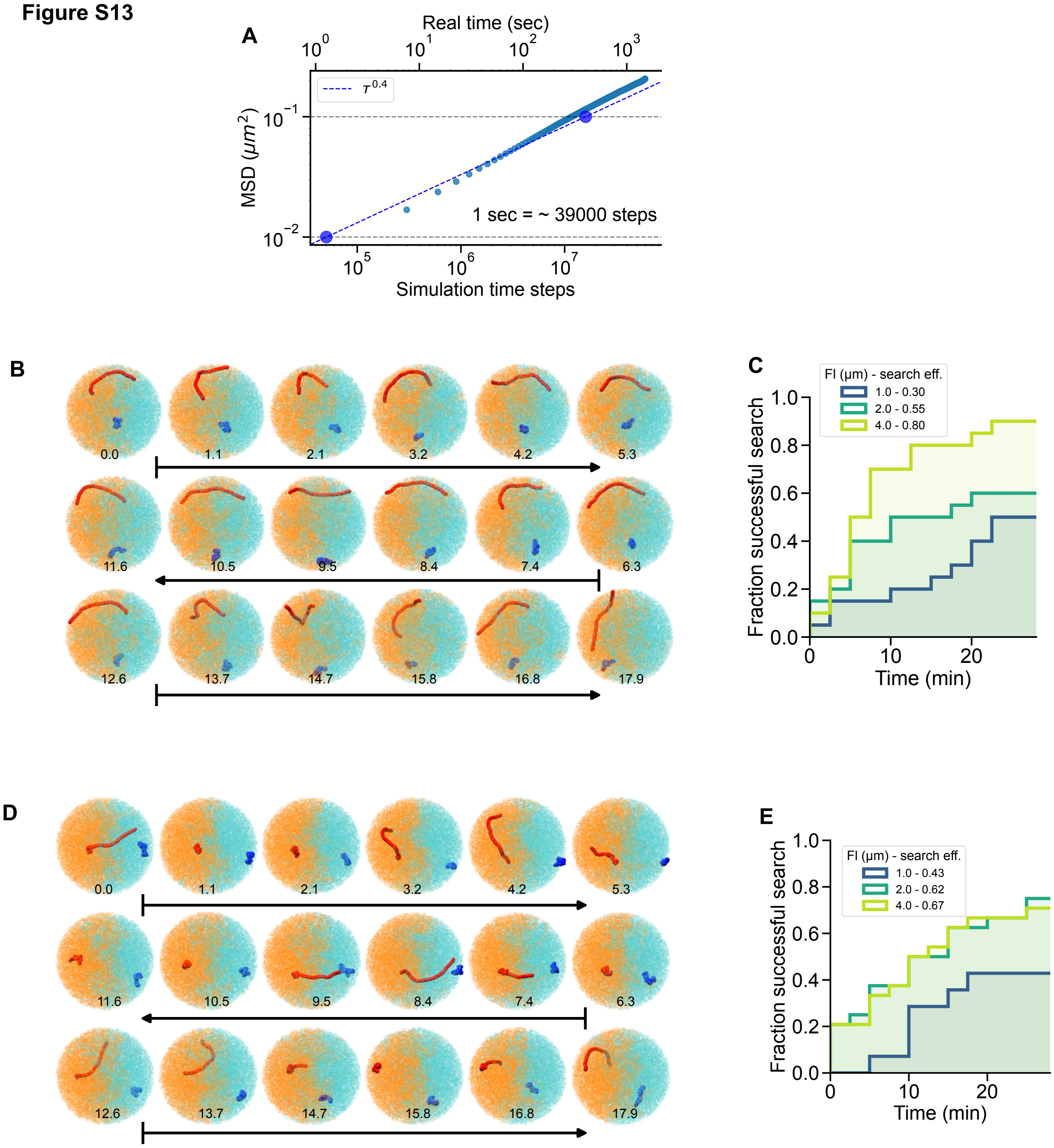


A
Real time (sec)
$10^0$ $10^1$ $10^2$ $10^3$
$\tau^{0.4}$
MSD ($\mu m^2$)
$10^{-1}$
$10^{-2}$
1 sec = ~ 39000 steps
$10^5$ $10^6$ $10^7$
Simulation time steps
B
0.0 1.1 2.1 3.2 4.2 5.3
11.6 10.5 9.5 8.4 7.4 6.3
12.6 13.7 14.7 15.8 16.8 17.9
C
Fl (μm) - search eff.
1.0 - 0.30
2.0 - 0.55
4.0 - 0.80
Fraction successful search
1.0 0.8 0.6 0.4 0.2 0.0
0 10 20
Time (min)
D
0.0 1.1 2.1 3.2 4.2 5.3
11.6 10.5 9.5 8.4 7.4 6.3
12.6 13.7 14.7 15.8 16.8 17.9
E
Fl (μm) - search eff.
1.0 - 0.43
2.0 - 0.62
4.0 - 0.67
Fraction successful search
1.0 0.8 0.6 0.4 0.2 0.0
0 10 20
Time (min)
