## Supplemental Table 2 for "Active transport of RecA filaments enables genome-wide homology search"

Table S2: Strains used in this study

| Strain name | Genotype | Strain construction/source |
| --- | --- | --- |
| NABC1 | NA1000 |  |
| NABC413 | P_lacI_-*lacI(hfa locus)*; P_lac_-*dnaA(dnaA locus)* | (1) |
| NABC446 | CB15N; Pxyl-recA mCherry::gent^R^ | (2) |
| NABC449 | CB15N; recN YFP::spec^R^ | (2) |
| NABC461 | P_lacI_-*lacI(hfa locus)*; P_lac_-*dnaA(dnaA locus)*; *I-SceI* site(after CCNA_00029)::tet^R^ ; Pvan-*ISceI*::chlor^R^ | (3) |
| NABC462 | PlacI-lacI(hfa locus); Plac-dnaA(dnaA locus); I-SceI site(after CCNA_00029)::tet^R^; Pvan-I- SceI::chlor^R^; ΔrecA::gent^R^ | (2) |
| NABC463 | P*_lacI_*-*lacI(hfa locus)*; P_lac_-*dnaA(dnaA locus)*; *I-SceI* site(after CCNA_00029)::tet^R^ ; Pvan-*ISceI*::chlor^R^ ; ΔrecN::gent^R^ | (2) |
| NABC467 | P_lacI_-*lacI(hfa locus)*; P_lac_-*dnaA(dnaA locus)*; *I-SceI* site(after CCNA_00029)::tet^R^ ; Pvan-*ISceI*::chlor^R^ ; mipZ-mCherry::kan^R^ ; Pxyl-recA-YFP::spec^R^ | (2) |
| NABC468 | PlacI-lacI(hfa locus); Plac-dnaA(dnaA locus); I-SceI site(after CCNA_00029)::tet^R^; Pvan-I- SceI::chlor^R^; mipZ-mCherry::kan^R^;Pxyl-recA-YFP::spec^R^; ΔrecN::gent^R^ | (2) |
| NABC517 | PlacI-lacI(hfa locus); Plac dnaA(dnaA locus); I-SceI site(after CCNA_00029)::tet^R^; Pvan-I-SceI::chlor^R^; Pxyl-recA mCherry::gent^R^; recN- YFP::spec^R^ | (2) |
| NABC1036 | P_lacI_-*lacI(hfa locus)*; P_lac_-*dnaA(dnaA locus)*; *I-SceI* site(after CCNA_00029)::tet^R^ ; Pvan-*ISceI*::chlor^R^ ; recN YFP::spec^R^ | pNABC489 transformed into NABC461 |
| NABC1037 | P_lacI_-*lacI(hfa locus)*; P_lac_-*dnaA(dnaA locus)*; *I-SceI* site(after CCNA_00029)::tet^R^ ; Pvan-*ISceI*::chlor^R^ ; mipZ-mCherry::kan^R^; recN YFP::spec^R^ | NABC1036 was transduced with mipZ mCherry lysate. |
| NABC1038 | PlacI-lacI(hfa locus); Plac dnaA(dnaA locus); I-SceI site(after CCNA_00029)::tet^R^; Pvan-*ISceI*::chlor^R^ ; Pxyl-recA mCherry::gent^R^ | NABC461 was transduced with Pxyl-recA mCherry lysate. |
| NABC1039 | PlacI-lacI(hfa locus); Plac dnaA(dnaA locus); I-SceI site(after CCNA_00029)::tet^R^; Pvan-*ISceI*::chlor^R^ ; Pxyl-recA GFP::spec^R^ | NABC461 was transduced with Pxyl-recA GFP lysate. |
| NABC1040 | PlacI-lacI(hfa locus); Plac dnaA(dnaA locus); Pxyl-YFP::kan^R^ | pXYFC-2 transformed into NABC413 |
| NABC1042 | PlacI-lacI(hfa locus); Plac dnaA(dnaA locus); I-SceI site(after CCNA_00029)::tet^R^; Pxyl-recA GFP::spec^R^; Pxyl-RecN-3Xflag::kan^R^ | pNABC1041 transformed into NABC1038 |
| NABC1043 | PlacI-lacI(hfa locus); Plac dnaA(dnaA locus); I-SceI site(after CCNA_00029)::tet^R^; Pxyl-recA GFP::spec^R^; Pxyl::kan^R^ | pBXMCS-2 was transformed into NABC1038 |
| NABC1044 | CB15N; RecNK35A | pNABC584 transformed into NABC1 |
| NABC1045 | CB15N; RecN-GFP::spec^R^ | pNABC1053 transformed into NABC1 |
| NABC1046 | CB15N; RecNK35A-GFP::spec^R^ | pNABC584 transformed into NABC1046 |
| NABC1047 | CB15N; Pxyl-recA-mCherry::gent^R^; RecNK35A GFP::spec^R^ | NABC1046 transduced with Pxyl-recA GFP lysate. |
| NABC1048 | PlacI-lacI(hfa locus); Plac dnaA(dnaA locus); I-SceI site(after CCNA_00029)::tet^R^; Pvan-I-SceI::chlor^R^; mipZ-CFP::gent^R^ | NABC461 was transduced with MipZ-CFP lysate. |
| NABC1049 | PlacI-lacI(hfa locus); Plac dnaA(dnaA locus); I-SceI site(after CCNA_00029)::tet^R^; Pvan-I-SceI::chlor^R^; mipZ-CFP::gent, Pmt1parS(CCNA_00104)::spec^R^ | NABC1049 was transduced with Pmt1parS(CCNA_00104) lysate. |
| NABC1050 | PlacI-lacI(hfa locus); Plac dnaA(dnaA locus); I-SceI site(after CCNA_00029)::tet^R^; Pvan-I-SceI::chlor^R^; mipZ-CFP::gent, Pmt1parS(CCNA_00104)::spec^R^ ParB (Pxylp1/pmt1, TL)::kan^R^ | NABC1050 was transduced with ParB (Pxylp1/pmt1) lysate. |
| NABC1051 | PlacI-lacI(hfa locus); Plac dnaA(dnaA locus); I-SceI site(after CCNA_00029)::tet^R^; Pvan-I-SceI::chlor^R^; mipZ-CFP::gent, Pmt1parS(CCNA_00104)::spec^R^ ParB, (Pxylp1/pmt1, TL)::kan^R^, ParS-P1 (CCNA_03776)::Rif^R^. | NABC1051 was transduced with ParA-P1(CCNA_03776) lysate. |
| NABC1052 | CB15N; Pxyl-recA-mCherry::gent^R^; Pvan-YFP::kan^R^ | pRVYFPC-2 was transformed into NABC446 |
