## Supplemental Table 3 for "Active transport of RecA filaments enables genome-wide homology search"

Table S3: Plasmids used in the study

| Plasmid | Construction details / Source | Antibiotic |
| --- | --- | --- |
| pNPTS138 | (1) | Kanamycin |
| pXGFPC-1 | (2) | Spectinomycin |
| pXYFPC-2 | (2) | Kanamycin |
| pRVYFPC-2 | (2) | Kanamycin |
| pNABC481 | (3) | Gentamycin |
| pNABC489 | (3) | Spectinomycin |
| pNABC584 | (3) | Kanamycin |
| pNABC1032 | (4) | Spectinomycin |
| pNABC1041 | Full length RecN was amplified from *C.crescentus* genome using forward primer SB168 and reverse primer SB173 harbouring 3Xflag as an overhang. pBXMCS-2 vector was linearized using forward primer SB169 and reverse primer SB145. Linearized vector backbone and amplified fragment were assembled using Gibson assembly to make C-terminal fused RecN-3Xflag. | Kanamycin |
| pNABC1053 | Last ~600bp of recN were amplified from C. crescentus gDNA using AB439 and AB445. egfp was amplified from pXYFPC-1 using AC305 and AB447. Spectinomycin resistance cassette was amplified using  AB363 and AB364. ~600bp downstream of recN was amplified from *C. crescentus* gDNA using AB365 and AB444. pNPTS138 vector was digested with BamHI/NheI. All amplified fragments and digested vector were assembled using Gibson assembly. | Spectinomycin |
