## Supplemental Table 4 for "Active transport of RecA filaments enables genome-wide homology search"

Table S4: Oligos used in the study

| Oligo | Sequence |
| --- | --- |
| SB145 | GGACCACGACATCGACTACAAGGACGACGACGACAAGTAAgaattcctgcagcccgggggatccact |
| SB168 | gtcggcgcttcagacgctcgagttttggggagacgaccatATGCTGATCGGCCTTTCCATCCGTGACGTC |
| SB169 | atggtcgtctccccaaaactcgagcgtctg |
| SB173 | TTACTTGTCGTCGTCGTCCTTGTAGTCGATGTCGT |
| AB439 | caagcttctctgcaggatatctgAAGGACGCGGCTGAGGCG |
| AB445 | cgaccggtgacgcgtaacgttGGCGTGAAGGGTCAGCAACG |
| AC305 | GAAAACAAACAGAAAGCGTTGGCGGCAGCAatggtgagcaagggcgaggag |
| AB447 | ttacttgtacagctcgtccatgccga |
| AB363 | tcggcatggacgagctgtacaagtaaccagaaccttgaccgaacgcag |
| AB364 | ctagatgccgactaccttggtgatctcg |
